# VAT1 enriches on liquid crystalline cholesteryl ester lipid droplets and regulates macrophage lipid storage

**DOI:** 10.64898/2026.12.11.773306

**Authors:** Alicja Brudnicka, Matthew Mitakidis, Hishara Keshani Gallage Dona, Ipsita Chakraborty, Mike Lange, Marcel Mettlen, Jeffrey McDonald, James A. Olzmann, Jessica Swanson, Theodoros Kelesidis, W. Mike Henne

## Abstract

Macrophages and other immune cells absorb blood-circulating lipids, yet how they effectively store and mobilize lipids remains incompletely understood. Lipid droplets (LDs) house cholesteryl-esters (CEs) and triglycerides (TGs) to support macrophage immune responses, but aberrant CE accumulation leads to lipotoxic foam cells and cardiovascular diseases. To identify molecular players influencing macrophage CE storage, here we establish a method to create TG-rich and liquid-crystalline CE-rich LDs in RAW 264.7 macrophage-like cells. We find that CE-rich LDs harbor a distinct proteome but remain small unless supplied TG that suppresses liquid-crystalline CE formation. Through proteomics we identify Vesicle Amine Transport 1 (VAT1), a macrophage-associated protein of unknown function that enriches on CE-rich LDs. Using cell-based assays and molecular dynamics simulations, we map the VAT1:LD binding interface, revealing VAT1 stepwise LD docking via electrostatic interactions followed by deep insertion of a hydrophobic loop that engages neutral lipids. VAT1 deeply inserts into CE-rich LDs, promoting lipid dynamics and lipid mobilization during lipolysis. In line with this, VAT1 depleted macrophages accumulate LDs and display foam cell signatures. Collectively, we propose VAT1 is a CE-rich LD-associated protein that promotes lipid dynamics for liquid-crystalline CE-rich LDs in a potentially atheroprotective manner.

## Introduction

Lipid droplets (LDs) are evolutionarily conserved organelles found in all domains of life, from prokaryotes to all eukaryotic lineages. Besides their primary function as lipid storage compartments, they are critically involved in cell signalling, inflammation, development, membrane remodelling, lipotoxicity buffering, and redox homeostasis^1,2^. LDs consist of a neutral lipid core, typically composed of triglyceride (TG) and cholesteryl ester (CE), surrounded by a phospholipid monolayer decorated with variety of proteins that define LD functions. LDs are not homogenous, but differ from each other based on size, neutral lipid or phospholipid content, and protein coat^3^. Remarkably, LDs can also vary in their neutral lipid organization, which is strongly influenced by CE solubility^4–6^. For example, while TGs and CEs typically form an amorphous mixture within the LD core, specific cellular conditions induce a transition to highly ordered liquid-crystalline (LC) CE lattices, as revealed by cryo-ET^5,7^. Our group and others have shown that this CE LC phase transition depends on the *TG:CE ratio* within LDs^6,8^. In budding yeast, such lipid reorganization can be induced by TG lipolysis, which depletes LD TG pools and therefore boosts CE concentrations to the LC phase transition threshold^4,6^. Remarkably, these LC phase transitions correlate with yeast LD proteome changes for largely unknown reasons, highlighting the need to investigate how changes in LD neutral lipids influence LD protein residency^6^. Additionally, LC phase CE-rich LDs accumulate in numerous diseases such as atherosclerosis^9^, stressing the importance of identifying proteins and molecular players that influence lipotoxic CE accumulation.

Historically, LC phase CE-rich structures (not yet called LDs at that time) have been observed for decades in histological samples of both healthy (ovaries, adrenal glands, brain, spinal cord, peripheral nerves) and pathological (gallbladder, eyes, arteries) organs and tissues^10–13^. Among these, the most well-studied tissue with LC-phase LDs is the arterial intima which, under pathogenic conditions, accumulates lipid-laden macrophages (also known as foam cells) associated with atherogenesis and cardiovascular diseases. Macrophages are fast responding, white blood cells of the innate immune system that support tissue homeostasis by clearing apoptotic or cancerous cells, and responding to extrinsic stimuli like pathogens, toxins, or excess circulating lipids^14,15^. Macrophages behaviours are strongly shaped by environmental cues, which drive metabolic changes to facilitate inflammatory responses and signalling. A signature of such metabolic rewiring is storing and utilizing lipids (often through LD biology). Dysregulation in this can lead to foam cell formation, where excess blood circulating cholesterol is absorbed and stored in LDs as CE^16^. Given that dysregulated CE storage in foam cells can drive cardiovascular diseases, a key question is *whether there are molecular players in macrophages that regulate CE storage and utilization*^17^.

To identify such molecular players, we first used HeLa cells to develop a cell-based system to generate TG- and CE-rich LDs, which can be thoroughly analysed by multiple techniques, including lipidomics, proteomics, and light and electron microscopy. We observed that LC-phase CE-rich LDs are typically small and resist expansion unless provided with conditions stimulating TG synthesis. We then applied this system to macrophage-like RAW 264.7 cells and performed proteomics on their isolated TG- and CE-rich LDs. Proteomics identified Vesicle Amine Transport 1 (VAT1), a poorly understood lipid-binding protein, which we found highly expressed in activated immune cells, and enriched on CE-rich LDs. Structure based analysis and molecular dynamics (MD) simulations revealed that VAT1 docks onto CE-rich LD surface via a stepwise process involving both electrostatically charged residues, and the deep insertion of a hydrophobic loop, providing VAT1 with access to neutral lipids. Functionally, we found VAT1 regulates CE-rich LD lipid storage. VAT1 depletion reduces LD lipid mobilization, and blunts lipopolysaccharide (LPS)-induced immune signalling. Furthermore, VAT1 depleted cells exhibited foam cell-like signatures in an *ex vivo* atherogenesis assay. Collectively, we propose that VAT1 demarcates CE-rich LDs and promotes lipid exchange on LC-phase CE-rich LDs, potentially functioning in an atheroprotective manner.

## Results

### CE-rich LDs manifest liquid-crystalline phases by polarized light microscopy, which are suppressed by TG stimulation

Previous work from our group and others indicate the neutral lipid content of LDs influences the organization and biophysical properties of the LD core^4–6^. Specifically, CE within the LD can form LC lattices, and this correlates with changes in the LD proteome for generally unknown reasons^6,18^. To begin dissecting how the organization of the LD core influences the surface proteome, we generated compositionally distinct TG- or CE-rich LDs in mammalian cells. We initially utilized HeLa cells, which are large and flat in cell culture, making them an optimal model for quantitative imaging. HeLa cells also offer easy genetic manipulation and scalability for biochemical analysis.

At high concentrations, CE will spontaneously phase transition from a disordered phase to a LC lattice^4,5,7,19,20^. Since LC materials are optically anisotropic they can be observed by a polarized light microscope equipped with polarizer and analyzer filters^7^. Given their highly ordered structure, the LC lattice within CE-rich LDs will exhibit high-contrast Maltese crosses on the microscope detector (Figure 1A). To investigate whether CE-rich LDs within HeLa cells contained these LC configurations, we applied polarized light microscopy to cells when cultured either in standard culture media (DMEM + 10 % fetal bovine serum, FBS) or additionally treated with oleic acid (OA) or methyl-β-cyclodextrin-conjugated cholesterol (CHO) to stimulate TG- or CE-rich LDs, respectively. Cells were fixed, stained with the LD dye LipiBlue, and examined by both polarized light and fluorescence microscopy. At baseline, in standard culture media HeLa cells contained small LDs dispersed throughout the cytoplasm (Figure 1B). Notably, many of these LDs were Maltese cross positive (∼17 Maltese cross-positive LDs per cell area), suggesting that even in typical cell culture conditions, cells contain numerous LC-phase LDs. The presence of LC-phase LDs is consistent with substantial CE levels (∼0.11 μg of CE per mg of wet cell mass vs <0.01 μg of TG per mg of wet cell mass on average) (Figure 1B-D, Figure S1A-C). We speculate these CE stores are partially due to the cholesterol present in lipoproteins within the FBS present in the media.

**Figure 1.**
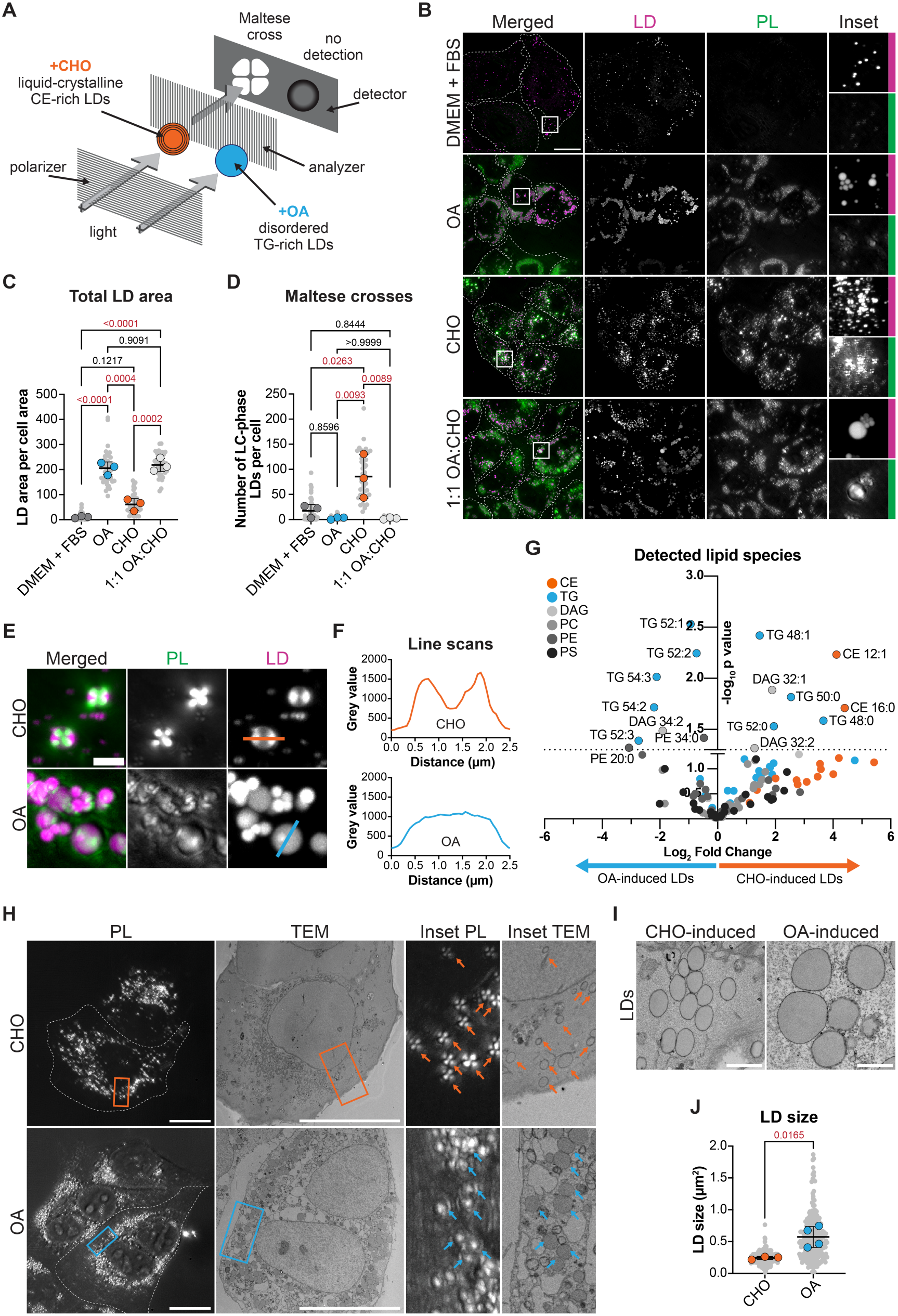
Cell based assay coupled with polarized light and electron microscopy uncover size and compositional differences between TG- and CE-rich LDs. **A.** Schematic of polarized light (PL) microscopy setup allowing for detection of liquid-crystalline, Maltese cross-positive LDs. CHO-induced, CE-rich LD is shown here in orange, while OA-induced, TG-rich LD is shown in blue. **B.** Confocal and PL microscopy images of HeLa cells exposed to standard cell culture medium (DMEM + 10% FBS) or treated with 500 μM OA, 170 μM CHO or 1:1 OA:CHO mixture (250 μM of each) for 18 h prior to cell fixation, and stain with LD dye LipiBlue (here in magenta). PL channel shown in green. Dashed lines indicate individual cell borders. Scale bar: 20 μm. **C.** Quantification of total LD area normalized to cell area, measured in cells presented in Panel B. For each condition, N (biological replicate) = 3, n (technical replicate) = 15 cells. Individual data points (small grey dots) and biological replicate means (big colored dots) with SD are displayed. p values were calculated with nested one-way ANOVA with multiple comparisons. **D.** Quantification of Maltese cross-positive LDs per cell area, measured in cells presented in Panel B. For each condition N = 3, n = 15 cells. Individual data points and biological replicate means with SD are displayed. p values were calculated with nested one-way ANOVA with multiple comparisons. **E.** Confocal and PL microscopy insets of representative CHO- and OA-induced LDs stained with LipiBlue (here in magenta). PL channel shown in green. Orange and blue lines correspond to line scans presented in Panel F. Scale bar: 2 μm. **F.** Intensity profile plots of LipiBlue LD signal shown in Panel E. **G.** Volcano plot of lipidomics analysis of isolated LDs form CHO- and OA-induced HeLa cells. Graph shows enriched lipids in CE-rich LDs compared to TG-rich LDs. Dots represent individual lipid species detected by LC-MS/MS (normalized by total lipids abundances in each condition), color-coded based on the lipid class that they belong to. Dots placed above the dotted line are statistically significant with p value <0.05 based on unpaired Welch’s t test. **H.** Matched PL and transmission electron microscopy (TEM) images of HeLa cells treated with CHO or OA. Dashed lines indicate individual cell borders. Arrows indicate corresponding LD signal events seen by PL microscopy and TEM. Scale bars: 20 μm. **I.** Representative TEM images of CHO- and OA-induced LDs. Scale bar: 1 μm. **J.** Quantification of LD size measured in CHO and OA treated HeLa cells. For CHO: N = 3 cells, n = 37 (N_1_), 56 (N_2_), and 151 (N_3_) LDs. For OA: N = 4 cells, n = 76 (N_1_), 45 (N_2_), 73 (N_3_) and 54 (N_4_) LDs. Individual data points and biological replicate means with SD are displayed. p value was calculated with nested t test.

We next examined how OA or CHO treatments influenced the presence of LC-phase LDs and their sizes. As expected, OA-stimulated LDs were generally larger than the LDs found in cells grown in DMEM + 10 % FBS, with total LD area measured of ∼205 μm^2^ per cell area, compared to only ∼11 μm^2^ per cell area for ‘baseline’ DMEM + 10 % FBS cells (Figure 1C)^21^. Of note, OA-treated cells contained very few Maltese cross-positive LDs (only ∼3 Maltese crosses per cell area) (Figure 1B, D). This correlated with the relatively high TG levels in OA-stimulated cells (∼0.71 μg of TG per mg of wet cell mass) and comparatively low CE levels (<0.01 μg of CE per mg of wet cell mass) (Figure S1A-C). This supported a model where high TG levels inhibit the transition of CE into its LC-phase.

In contrast, CHO treated cells exhibited many more Maltese cross-positive LDs (∼85 Maltese cross-positive LDs per cell area) (Figure 1B, D), which tightly correlated with higher CE content (∼0.26 μg per mg of wet cell mass) and comparatively lower TG (<0.01 μg per mg of wet cell mass on average) (Figure S1A-C). These CE-rich LDs appeared much smaller compared to the TG-rich LDs in OA-induced cells (Figure 1B, C), with a total LD area of ∼61 μm^2^ per cell area. This was supported by electron microscopy, indicating LDs formed in CHO-treated cells were small and uniform (LD area of ∼0.24 μm^2^) compared to OA-treated cells (∼0.57 μm^2^) (Figure 1I,J).

We hypothesized that LC-phase CE-rich LDs were small because they may resist the growth typically observed with LDs more rich in TG. Since LC phase LDs require a high CE-to-TG ratio, we reasoned that co-incubation of cells with both OA and CHO would provide additional TG stores within CE-rich LDs, enabling them to remain liquid and grow^4–7^. To test this, we monitored Maltese cross LD prevalence when OA and CHO were added together to HeLa cells at a 1:1 ratio (1:1 OA:CHO). Interestingly, this OA:CHO addition led to morphologically heterogeneous LDs, but with a total LD area per cell similar to OA treatment alone (∼218 μm^2^ versus ∼205 μm^2^, respectively) (Figure 1B, C). This supports the model where CE-rich LD stores can be expanded when provided with additional TG stores. Of note, OA:CHO-stimulated cells displayed very few Maltese cross-positive LDs (only ∼2 Maltese cross LDs per cell area) (Figure 1B, D). Biochemical measurements confirmed CE and TG levels in these cells were similar (∼0.47 μg TG per mg of wet cell mass and ∼0.43 μg CE per mg of wet cell mass) (Figure S1A-C). Collectively, this supports a model where LDs with a high CE:TG ratio contain LC-phase CE lattices, but remain small unless provided with additional TG.

During imaging we noticed that LipiBlue exhibits a distinct staining pattern in CHO-stimulated (CE-rich) LDs compared to OA-stimulated (TG-rich) LDs, which manifested a uniform LipiBlue staining pattern in the TG-rich core. Because a CE lattice could also affect how a fluorescent dye distributes within LDs, we compared LipiBlue staining patterns across the OA- and CHO-treated cells. Indeed, Maltese cross-positive CE-rich LDs displayed a “cat eye” ring-like patterning of LipiBlue (Figure 1E, F). This is similar to LD staining observed in previous studies, where LDs containing LC-phase CE were irregularly stained by fluorescent dyes that may not be able to accumulate within the center of the LD core, potentially due to the LC lattice of CE^5,8^.

To further investigate the lipidome of TG-rich and CE-rich LDs, we isolated LDs from OA- or CHO-stimulated HeLa cells and performed liquid chromatography-mass spectrometry (LC-MS) (Figure 1G and Figure S1D-F, Table S1). As expected, lipidomics confirmed that OA- or CHO-stimulated LDs were enriched with either TG or CE, respectively (Figure 1G). It also revealed that TG species of OA or CHO-stimulated cells exhibited distinct acyl chain saturations in each LD population (albeit at different relative TG amounts). For example, TG detected within CE-rich LDs were enriched with fully saturated (TG 48:0, TG 50:0, and TG 52:0) or monounsaturated (TG 48:1) acyl chains (Figure 1G and Figure S1E). In contrast, TGs in TG-rich LDs exhibited more unsaturated acyl chains, including polyunsaturated fatty acid (PUFA) TG species like 52:2, 52:3, 54:2, and 54:3. These TG-rich LDs also exhibited increased PUFA diacylglycerol (DAG) levels and reduced saturated DAG (Figure 1G and Figure S1E). Lipidomics did not suggest major differences in the fatty acid profiles of phosphatidylethanolamine (PE), phosphatidylcholine (PC), or phosphatidylserine (PS) between OA- or CHO-induced LDs (Figure 1G and Figure S1F). Collectively, this suggests that OA or CHO addition to HeLa cells generates predominantly TG- or CE-rich LDs, respectively, with distinct TG acyl chain saturation providing a robust system to investigate LD:protein relationship in a macrophage-like cell model, which is explored below.

### Correlative light and electron microscopy (CLEM) validates Maltese cross-positive LDs

To further investigate the size differences between OA- and CHO-stimulated LDs at higher resolution, as well as validate that the observed Maltese crosses correspond to *bona fide* LDs, we next conducted correlative light and electron microscopy (CLEM). HeLa cells were cultured on gridded MatTek dishes, then treated with OA or CHO, fixed, and imaged by polarized light microscopy prior to electron microscopy sample processing (Figure S1G). As predicted, CLEM confirmed that the Maltese cross patterns observed in the CHO-treated cells corresponded to the LDs as seen in TEM micrographs (Figure 1H). As noted above, CHO-stimulated Maltese cross-positive LDs were typically smaller and more uniform (LD area of ∼0.24 μm^2^) compared to OA-stimulated LDs, which were typically larger with a more heterogenous size range (LD area ∼0.57 μm^2^) (Figure 1I, J). This supports the observation that CE-rich LC phase LDs are typically small compared to TG-rich LDs, and we speculate they may resist growth, potentially due to the rigidity of the LC lattice (this is examined in the MD simulations below). Motivated by these findings, we next leveraged this system to interrogate how neutral lipid compositions influence the LD proteome in a cell type that typically stores significant levels of both TG and CE: macrophage-like RAW 264.7 cells.

### OA- and CHO-stimulated LDs exhibit distinct proteomes

Macrophages are an optimal model to study LD heterogeneity. Macrophage absorb blood-circulating lipoproteins rich in TG and CE, and utilize both lipids to execute their roles in immunity^22^. Previous studies reported that TG- and CE-rich LDs display distinct proteomes in budding yeast, but how such LD proteomes differ in mammalian cells such as macrophages is less understood^23^. Importantly, excessive macrophage lipid storage can lead to foam cell formation, which contributes to cardiovascular diseases including atherosclerosis^24–26^. Murine immune cells - RAW 264.7 - provide an optimal macrophage-like model, as they exhibit active lipid metabolism and readily store TG and CE, providing a system for studying crosstalk between lipid metabolism and immune signalling^27^.

We began by culturing and stimulating RAW 264.7 cells with OA or CHO to drive LD formation. After collecting the cells, we used a well-established gradient centrifugation protocol to isolate LDs^28^. Next, we extracted proteins from the isolated LD fractions and conducted unbiased LC-MS/MS proteomics (see Methods section) (Figure 2A, Table S2). After accounting for background proteins, we observed 1162 proteins elevated in OA- and CHO-stimulated LDs. Remarkably, 976 of these were detected on both the OA- and CHO-stimulated LDs, suggesting these two LD populations shared much of their proteomes, albeit in different relative abundances (Figure 2B). Among shared proteins we detected known LD factors like Perilipin 2 (PLIN2), Adipose Triglyceride Lipase (ATGL), Sterol O-Acyltransferase 1 (SOAT1), and DeHydrogenase/ReductaSe 3 (DHRS3)^29^. We performed Gene Ontology (GO) term analysis, revealing top-scoring GO terms for OA-stimulated LDs are associated with biological processes such as fatty acid and glycerophospholipid metabolism. In contrast, CHO-stimulated LDs displayed different top-ranking categories, including factors involved in RNA degradation and viral infection (Figure S2A).

**Figure 2.**
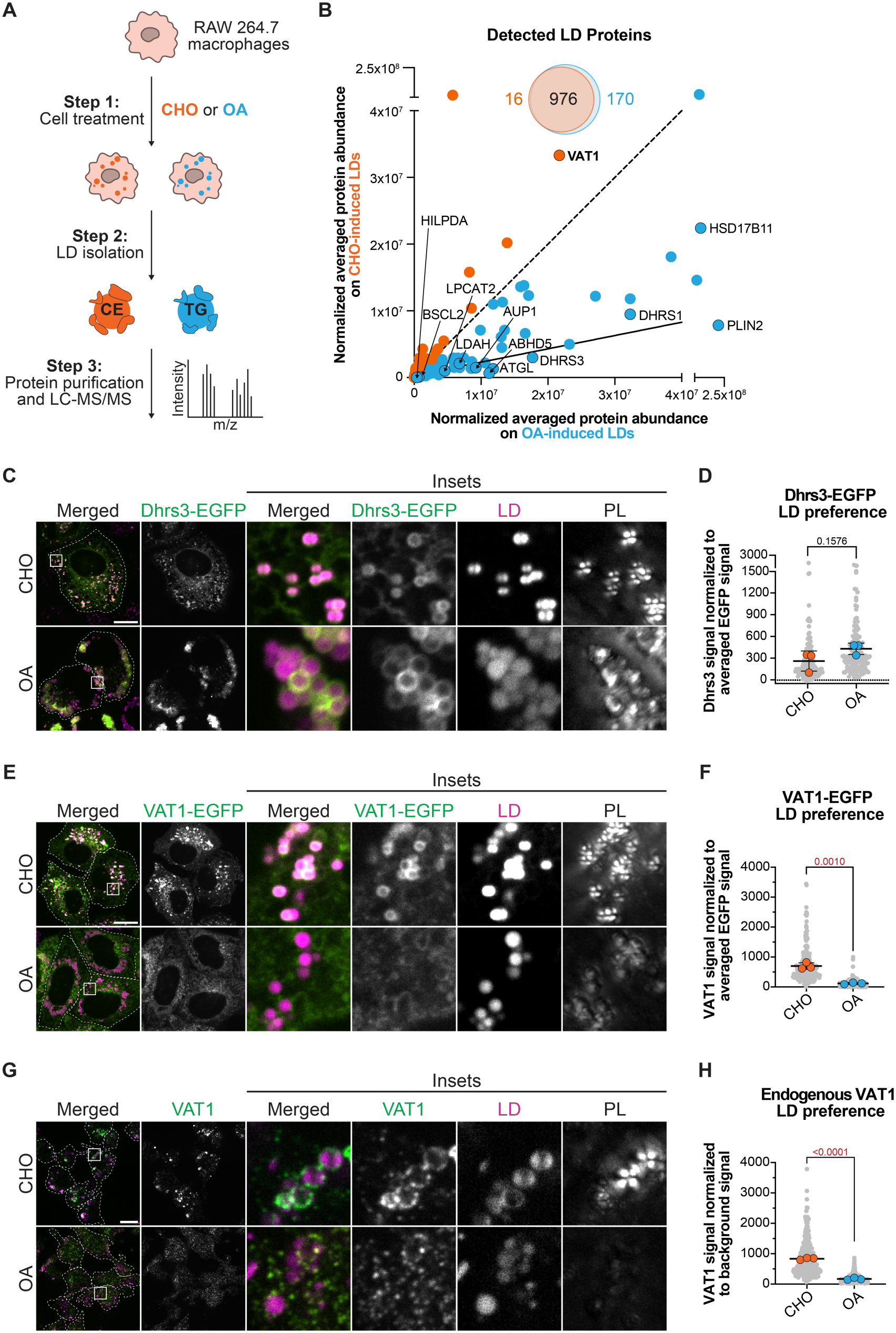
Proteomics analysis reveals VAT1 as a CE-LD enriched protein. **A.** Schematic of proteome analysis of isolated CHO- and OA-induced LDs in RAW 264.7 cells. **B.** Simple linear regression plot of averaged protein abundances on CHO- and OA-induced LDs. Each dot represents an individual protein upregulated on either CHO- (orange) or OA- (blue) induced LDs. Black solid line represents simple linear regression (best fit) line. Black dashed line represents identity line, where each x = y. At top of the plot, Venn diagram showing the number of proteins positively identified on CHO- (orange circle) or OA-(blue circle) induced LDs in RAW 264.7 cells (after data normalization and background subtraction). **C.** Confocal and polarized light (PL) microscopy images of HeLa cells transfected with Dhrs3-EGFP (green), treated with 170 μM CHO or 500 μM OA for 18 h, fixed and stained with LipiBlue (LD channel, here in magenta). Dashed lines indicate individual cell borders. Scale bar: 15 μm. **D.** Quantification of Dhrs3-EGFP signal (normalized to EGFP mean grey signal) on CHO- or OA-induced LDs shown in Panel C. For each condition, N (biological replicate) = 3, n (technical replicate) = 50 LDs measured in 10 cells. Individual data points (small grey dots) and biological replicate means (big colored dots) with SD are displayed. p value was calculated with nested t test. **E.** Confocal and PL microscopy images of HeLa cells transfected with VAT1-EGFP (green), treated with 170 μM CHO or 500 μM OA for 18 h, fixed and stained with LipiBlue (magenta). Dashed lines indicate individual cell borders. Scale bar: 15 μm. **F.** Quantification of VAT1-EGFP signal (normalized to EGFP mean grey signal) on CHO- and OA-induced LDs shown in Panel E. For each condition, N = 3, n = 100 LDs measured in 10 cells. Individual data points and biological replicate means with SD are displayed. p value was calculated with nested t test. **G.** Confocal and PL microscopy images of RAW 264.7 cells treated with 170 μM CHO or 500 μM OA for 18 h, and immunostained with VAT1 (green) following LD stain with LipiBlue (magenta). Dashed lines indicate individual cell borders. Scale bar: 10 μm **H.** Quantification of endogenous VAT1 signal (normalized to the background signal) on CHO- and OA-induced LDs shown in Panel G. For each condition, N = 3, n = 100 LDs measured in 10 cells. Individual data points and biological replicate means with SD are displayed. p value was calculated with nested t test.

To begin validating the proteomics, we interrogated literature, finding that PLIN2 was previously reported to preferentially decorates TG-rich LDs, which we also observed (Figure 2B)^30^. Next, we selected proteins enriched on either OA- or CHO-stimulated LDs to directly assay for LD localization. For OA-stimulated LDs, we selected Dhrs3, and ectopically expressed it with a C-terminal EGFP tag in OA- or CHO-treated HeLa cells for easy imaging. Consistent with its proteomic profile, Dhrs3-EGFP was detected on both OA- and CHO-stimulated LDs, and showed moderate enrichment on OA-stimulated LDs (∼1.6-fold higher signal on OA-stimulated LDs) (Figure 2C, D).

Next, we investigated Vesicle Amine Transport 1 (VAT1), a relatively uncharacterized protein enriched in the CHO-stimulated LD proteomic dataset. To confirm this enrichment, VAT1-EGFP was expressed in OA or CHO-stimulated HeLa cells. Strikingly, VAT1-EGFP was detectable on both LD types, but showed a significant ∼6-fold enrichment on CHO-stimulated LDs compared to TG-rich LDs (p=0.0010) (Figure 2E, F). In addition to LD localization, we also noted a pool of VAT1-EGFP that targeted to the Golgi, which co-localized with Golgi marker GM130, consistent with previous reports that VAT1 may target to multiple organelles (see section below for further discussion of VAT1) (Figure S2B, C)^31^.

To further validate that VAT1 was associated with LDs, we immunostained for endogenous VAT1 in RAW 264.7 cells. Indeed, endogenous VAT1 was clearly detectable on CHO-stimulated LDs that were Maltese cross positive (Figure 2G, H). In contrast, endogenous VAT1 was not obviously detectable on OA-stimulated LDs (p= <0.0001). Importantly, we confirmed that VAT1 expression levels were similar following OA or CHO treatments (p=0.5272), suggesting that differences in VAT1 LD localization were not simply due to differences in VAT1 expression (Figure S2D, E).

We hypothesized VAT1 detected enrichment on CE-rich LDs may be due to its longer residency on CE-rich LDs compared to TG-rich LDs. To investigate this, we conducted live-cell fluorescence recovery after photobleaching (FRAP) imaging of VAT1-EGFP on TG- or CE-rich LDs (Figure S2F-I). We stimulated HeLa cells with OA or CHO, then photobleached individual LDs exhibiting a VAT1-EGFP signal, and monitored its fluorescence recovery. Indeed, VAT1-EGFP displayed a longer half-time of recovery on CE-rich LDs compared to TG-rich LDs (∼44 sec on CE-rich LDs versus ∼30 sec on TG-rich LDs) (Figure S2H, I). This collectively supports a model where VAT1 enriches on CE-rich LDs, and exhibits dynamics on and off the LD surface.

### VAT1 binding to LDs requires hydrophobic residues in its loop region

Previous crystallographic and biochemical studies indicate that VAT1 is a soluble lipid-binding protein which can transport acidic phospholipids *in vitro* between donor and acceptor liposomes^32^. Originally described as a highly expressed protein in the electric lobe of marine ray fish, VAT1’s roles *in vivo* are less understood^33^. One report suggests it may function in interorganelle phospholipid transport between the ER and mitochondria^31^. To our knowledge, its role in LD biology has not been described, which motivated us to investigate its connection with LDs and macrophage biology.

Given its association with CE-rich LDs, we first examined tissue expression profiles of VAT1 using publicly available single-cell mRNA-sequencing (RNAseq) datasets. VAT1 is broadly expressed across many tissues but highly expressed in immune cells including basophils and macrophages^34^. Consistent with this, recent work indicates a correlation between VAT1 expression and macrophage immune cell activity in gastric cancer^35^. Furthermore, expression clustering and correlative analysis in the Human Protein Atlas indicate that VAT1 clusters with cholesterol metabolism-related proteins (VAT1 sorted into Cluster 4: ‘Adrenal Gland and Steroid Metabolism’ related proteins)^34^. Moreover, a recent study indicates that patients with elevated VAT1 in their blood display lower incidences of high-risk atherogenic plaques^36^. All these observations supported a potential role of VAT1 in cholesterol and immune cell biology, motivating us to dissect its role on CE-rich LDs.

Though the crystal structure of human VAT1 has been determined (PDB ID: 6K9Y), we further examined the AlphaFold model of mouse VAT1 given that murine RAW 264.7 cells were utilized in this study^32^. Both structures reveal a prominent loop region on the protein surface that contains two conserved tryptophans (W) at positions 318 and 319 of mouse VAT1, which were previously found to be required for *in vitro* liposome binding^32^ (Figure 3A, B, loop region in light blue). To examine whether these W residues were required for VAT1 LD association, we generated a VAT1-EGFP mutant with both W318 and W319 mutated to alanine (A) (hereon referred to as W318A_W319A), and compared its LD targeting to wild-type (WT) VAT1-EGFP. Whereas WT VAT1-EGFP targeted to LDs in HeLa cells, VAT1-EGFP W318A_W319A lost detectable LD targeting, instead localizing throughout the cytoplasm (Figure 3C-F). Importantly, we confirmed that the VAT1-EGFP W318A_W319A mutant was expressed at similar levels to WT VAT1-EGFP (Figure S3A, B). This indicates that W318 and W319 are required for VAT1 LD association.

**Figure 3.**
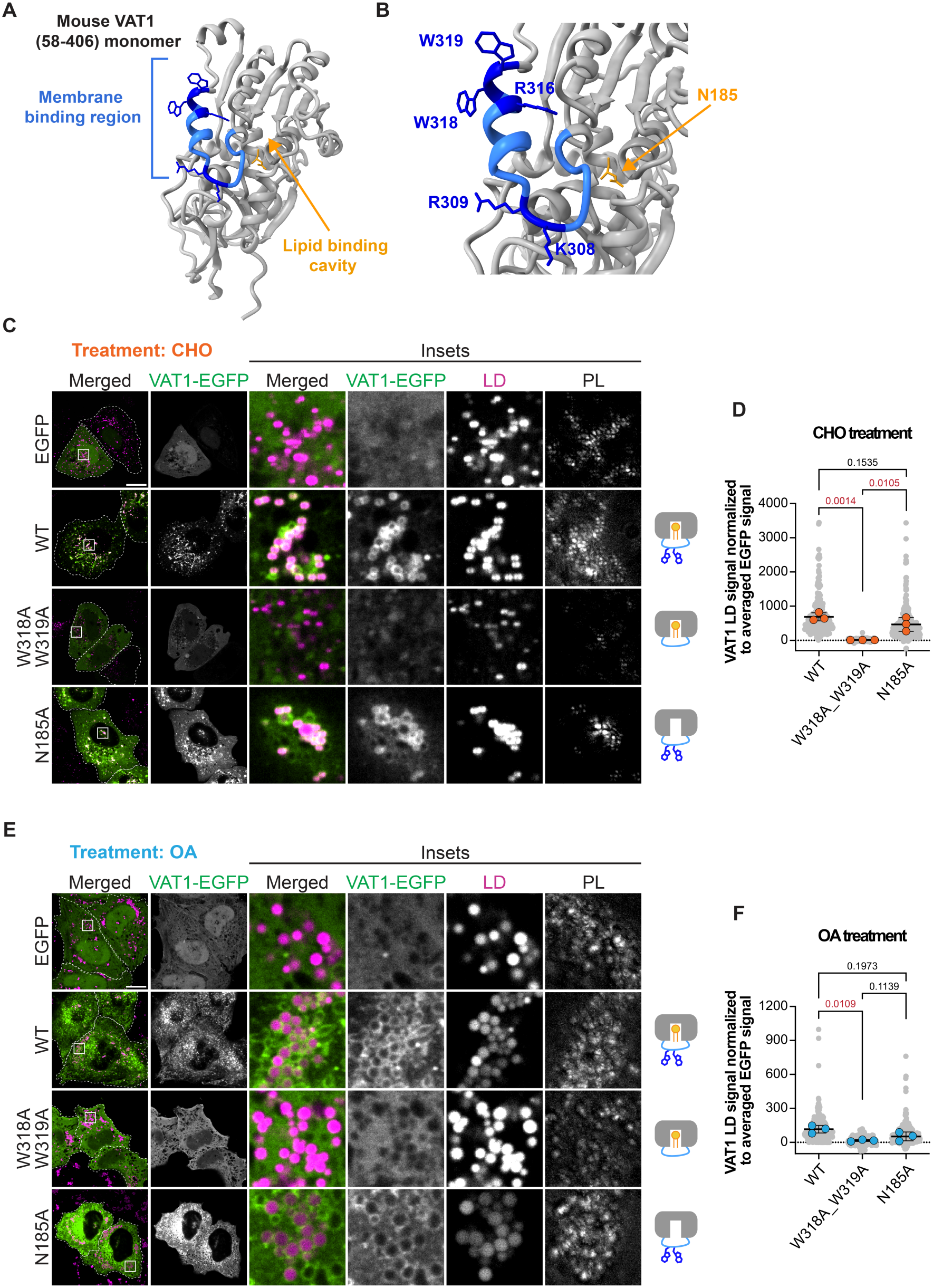
Structure-guided investigation of VAT1’s membrane binding region with two tryptophane residues critical for LD binding. **A.** AlphaFold3 prediction of mouse VAT1 monomer structure (residues 58-406). Light blue color indicates membrane binding region of VAT1 with key residues highlighted in royal blue. Lipid binding cavity of VAT1 is pointed out by yellow arrow. **B.** Zoomed in view of membrane and lipid binding region of VAT1. **C.** Confocal and polarized light (PL) microscopy images of HeLa cells transfected with EGFP (Ctrl), VAT1-EGFP (WT), membrane binding (W318A_W319A) and lipid binding (N185A) VAT1-EGFP mutants (green). Cells were treated with 170 μM CHO for 18 h, fixed and stained with LipiBlue (magenta). Dashed lines indicate individual cell borders. Scale bar: 15 μm. **D.** Quantification of VAT1-EGFP (WT, W318A_W319A and N185A) signal (normalized to EGFP mean grey signal) on CHO-induced LDs shown in Panel C. For each condition, N (biological replicate) = 3, n (technical replicate) = 100 LDs measured in 10 cells. Individual data points (small grey dots) and biological replicate means (big colored dots) with SD are displayed. p values were calculated with nested one-way ANOVA with multiple comparisons. **E.** Confocal and PL microscopy images of HeLa cells transfected with EGFP, VAT1-EGFP WT, W318A_W319A, and N185A (green). Cells were treated with 500 μM OA for 18 h, fixed and stained with LipiBlue (magenta). Dashed lines indicate individual cell borders. Scale bar: 15 μm. **F.** Quantification of VAT1-EGFP (WT, W318A_W319A and N185A) signal (normalized to EGFP mean grey signal) on OA-induced LDs presented in Panel E. For each condition, N = 3, n = 100 LDs measured in 10 cells. Individual data points and biological replicate means with SD are displayed. p values were calculated with nested one-way ANOVA with multiple comparisons.

Because VAT1 is a proposed lipid-binding protein, we next mutated a key residue in its lipid-binding cavity, asparagine (N) 185, to alanine (hereon referred to as N185A), which reduced lipid transport *in vitro* (Figure 3A, B)^32^. When expressed in HeLa cells treated with CHO or OA, we found that VAT1-EGFP N185A mutant decorated LDs similarly to WT VAT1-EGFP (Figure 3C-F). Collectively, this suggests that VAT1 targets to the LD surface from the cytoplasm, indicating it may function as a Cytoplasm-to-LD (CYTO-LD) targeting protein, with its loop residues - W318 and W319 - required for LD anchoring.

### Molecular dynamics simulations indicate VAT1 associates with LDs in a stepwise process involving electrostatic and hydrophobic interactions

To investigate how VAT1 interacts with LDs at molecular resolution, we employed all-atom molecular dynamics (MD) simulations. In these simulations, mouse VAT1 was monitored during its association with different model LDs containing a phospholipid monolayer surface and different neutral lipid cores. The LD phospholipid monolayer was consistent across models and composed of 1-palmitoyl-2-oleoyl-*sn*-glycero-3-phosphocholine (POPC), 1,2-dioleoyl-*sn*-glycero-3-phosphoethanolamine (DOPE), and the charged lipid 1-stearoyl-2-arachidonoyl-*sn*-glycero-3-phosphoinositol (SAPI) in an 88:37:10 ratio. For the LD neutral lipid core, we generated three variants: a TG-rich LD (100 % TG, denoted as Model 1 ‘TG’), a LC-phase CE-rich LD (90 % cholesteryl oleate to 10 % TG, denoted as Model 2 ‘CE’), and a CE:TG mixed LD in a 1:1 ratio (denoted as Model 3 ‘CE 50’) (Figure 4A). Simulations were run for 8-10 μs starting from fully equilibrated LD systems (previously described in ^18,37^) and using established ground rules for semi-isotropic pressure scaling, and proteins allowed to independently associate with the upper and lower monolayers to avoid surface tension artifacts^38^. Since crystallographic studies indicated that VAT1 can form a dimer *in vitro*, it was modelled as a homodimer in simulations^32^.

**Figure 4.**
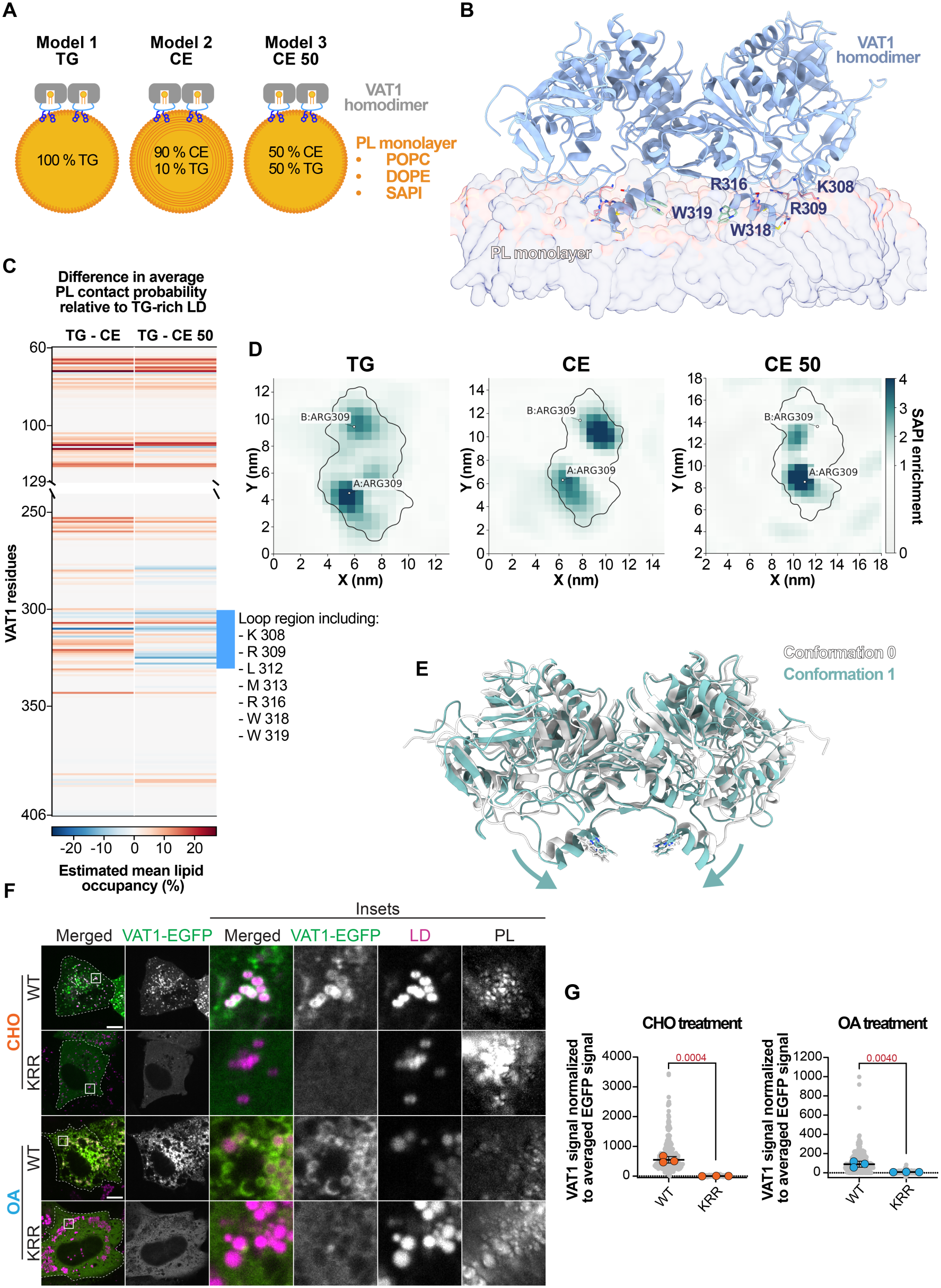
Molecular dynamics simulations disclose importance of hydrophobic and electrostatic interactions in VAT1 LD docking. **A.** Schematics of VAT1/LD models simulated indicating their core composition and phase: a TG-rich LD with 100% TG, a CE-rich liquid crystalline LD with a 90:10 ratio of CE:TG, and a CE:TG mixed LD with a 50:50 ratio. **B.** Final simulation configuration of the TG-rich LD showing both wings of VAT1 embedded in the phospholipid monolayer surrounding the LD core. Key VAT1 residues at the protein-lipid interface are highlighted. **C.** Per-residue differences in the average phospholipid contact probability between the LD models, highlighting increased protein-membrane interactions in the TG-rich LD in the wing region (residues ∼70-120) and near the penetrating pore loops (residues ∼255-345) but decreased interactions for specific penetrating residues due to interactions with neutral lipids (see Figure S4D). **D.** Two-dimensional SAPI enrichment maps for each LD system. Local SAPI mole fractions were normalized relative to the corresponding bulk fraction measured in the same leaflet. Values greater than 1 indicate enrichment. **E.** Comparison of initial (white) and final (blue) VAT1 structures highlighting a hinging motion that is consistently induced by monolayer association regardless of the neutral lipid composition. In each LD system the two pore loops close together as M312 and L311 reach downward into the PL tails and the wings lined by basic residues spread open, engaging phospholipid head groups. **F.** Confocal and polarized light (PL) microscopy images of HeLa cells transfected with VAT1-EGFP (WT) and K308A_R309A_R316A electrostatic mutant (KRR) (green). Cells were treated with 170 μM CHO or 500 μM OA for 18 h, fixed and stained with LipiBlue (magenta). Dashed lines indicate individual cell borders. Scale bar: 10 μm. **G.** Quantification of VAT1-EGFP WT and KRR signal (normalized to EGFP mean grey signal) on CHO- and OA-induced LDs shown in Panel F. For each condition, N (biological replicate) = 3, n (technical replicate) = 100 LDs measured in 10 cells. Individual data points (small grey dots) and biological replicate means (big colored dots) with SD are displayed. p values were calculated with nested t tests.

Intriguingly, simulations revealed that VAT1 readily associated with and embedded into all LD surface monolayers, regardless of neutral lipid composition (Figure 4B). This is striking given the exclusion of much smaller amphipathic helices of other proteins, such as MLX, from the CE-rich monolayer due to its tighter phospholipid packing and decreased packing defects, indicating that VAT1 manifests robust LD interactions^39,40^. In each model, the simulations supported a stepwise association mechanism for VAT1 binding to the LD surface (Figure S4A). Initial interactions involved positively charged residues at positions 308-316 flanking the membrane-embedding region of VAT1 that engages phospholipid headgroups (Figure 4B, S4A). The VAT1 dimer then tilted to one side as these interactions were established (Figure S4A), followed by hydrophobic residues M313 and L312 embedding along with the entire 301-331 loop regions also containing W318 and W319 from both monomers. As the loop embedded into the phospholipid tails, the other monomer was pulled into the monolayer to ultimately form a symmetrically embedded VAT1 dimer (Figure 4B). Importantly, this supports the *in vivo* observation that W318 and W319 are involved in LD targeting (Figure 3C-F).

It should be noted that although all three tested LD models have similar bound conformations, in Model 1 (TG-rich LD) VAT1 embedded slightly deeper into the monolayer compared to the Model 2 (CE-rich LD), with a broader range of protein-lipid interactions (Figure S4B) and larger fluctuations (Figure S4C). This is consistent with the LC-phase LDs being more mechanically rigid and less deformable upon VAT1 binding^41^. We also noted differences in VAT1 phospholipid occupancy (PL occupancy), with multiple regions showing increased protein-PL interactions in the Model 1 (TG-rich LD) (red in Figure 4C), consistent with deeper embedding. Curiously, the loop region encoding W318 and W319 also showed distinct patterns of less PL interactions (blue in Figure 4C) for both the Model 2 (CE-rich LD) and Model 3 LD (CE 50). Further inspection revealed that phospholipid:VAT1 interactions were gradually replaced by TG:VAT1 interactions as the simulations progressed, with specific residues involved (particularly R309, N310, L311 and M312) (Figure S4D-F). This more readily occurred in Model 1 (TG-rich LD), but it eventually also happened in Model 2 (CE-rich LD) and 3 (CE 50) once TG was able to bind the VAT1 loops (Figure S4F). Along with loop embedding, a consistent conformational motion was observed in each LD model where VAT1 appeared to ‘pinch’ its loops downward into the LD as the loops embedded (Figure 4E, SMovies 1-3). This conformational hinge motion supported a role for VAT1 in deeply embedding into the LD to access and bind neutral lipids. Collectively, this indicates VAT1 is able to engage all LD types in these simulations, and its loop region can penetrate LD deep enough to form direct interactions with both phospholipids and neutral lipids.

As noted above, MD simulations revealed several electrostatic interactions that contribute to the VAT1:LD association. In fact, these positively charged residues formed direct contacts with the negatively charged headgroups of SAPI lipids in the LD monolayer, creating clusters of SAPI lipids around the VAT1 interface (Figure 4D). To empirically verify whether these electrostatic VAT1 amino acids contributed to VAT1 LD association in cells, we mutated three of them (lysine (K) 308, arginine (R) 309, and R316) to A (generating VAT1-EGFP K308A_R309A_R316A, defined here as the ‘VAT1-EGFP KRR’ mutant). We expressed VAT1-EGFP KRR in HeLa cells treated with OA or CHO, and monitored its LD association. Consistent with MD simulations, the VAT1-EGFP KRR mutant failed to localize to the LDs (Figure 4F, G). Importantly, we confirmed that the KRR mutation did not reduce VAT1 protein abundance *in vivo*, and it was in fact elevated compared to WT (Figure S4G, H). Collectively, this suggests that VAT1 utilizes both hydrophobic and electrostatic residues for LD docking. This supports a model for stepwise LD association, where VAT1 initially docks onto the LD surface via electrostatic interactions, then deeply inserts its loop region to anchor VAT1 into the LD and access the neutral lipids.

### VAT1 overexpression promotes growth of CE-rich LD in HeLa cells

MD simulations indicated that VAT1 can deeply insert into LDs, making contact with both phospholipids and neutral lipids. From this, we hypothesized that VAT1 may interact with the CE lattice of LC-phase LDs, potentially disrupting lattice organization and promoting LD lipid dynamics. If true, VAT1 overexpression could result in increased LD lipid storage and LD growth during periods of active lipogenesis.

To test this, we examined total LD stores in cells overexpressing VAT1 following their exposure to CHO to stimulate CE lipogenesis (Figure 5A-D). VAT1-EGFP overexpression indeed increased total LD area normalized to cell area (∼0.063 μm^2^ for control cells (EGFP alone), versus ∼0.103 μm^2^ for VAT1-EGFP, p=0.0321). VAT1-EGFP expressing cells displayed more visible LDs, as well as many larger ones. Importantly, this LD increase was fully suppressed by expression of the VAT1 W318A_W319A mutant (normalized total LD area of only ∼0.055 μm^2^), indicating that VAT1 requires LD binding to promote LD stores. Strikingly, the VAT1 lipid-binding mutant N185A also failed to increase total LD area in CHO-treated cells (LD area only ∼0.077 μm^2^ for N185A compared to 0.063 μm^2^ for EGFP, p=0.4217) (Figure 5A, B). These results support a model where an over-abundance of VAT1 promotes LD lipid storage in cells stimulated for CE synthesis, and this requires VAT1 LD targeting and the lipid binding pocket.

**Figure 5.**
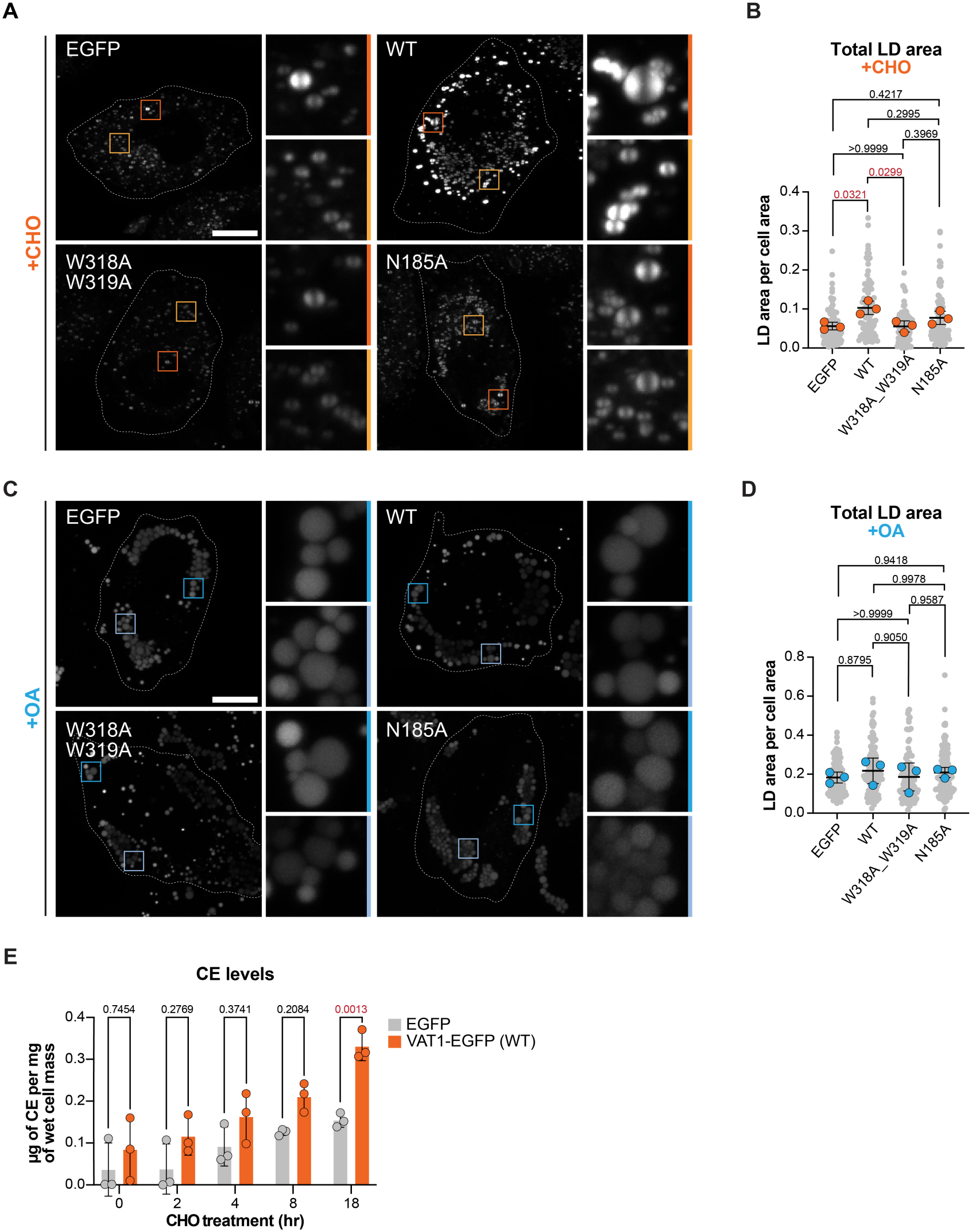
VAT1 overexpression promotes CE storage and LC-phase LD expansion. **A, C.** Confocal microscopy images of HeLa cells transfected with EGFP (Ctrl), VAT1-EGFP (WT), membrane binding (W318A_W319A) and lipid binding (N185A) VAT1-EGFP mutants. Cells were treated with 170 μM CHO (**A**) or 500 μM OA (**C**) for 18 h, fixed and stained with LipiBlue. Dashed lines indicate individual cell borders. Scale bar: 10μm. **B, D.** Quantification of total LD area in CHO (**B**) and OA (**D**) treated HeLa cells presented in Panel A and C. Total LD area was measured based on LipiBlue signal normalized to cell area and EGFP mean grey value. For each condition, N (biological replicate) = 3, n (technical replicate) = 29 (**B**) and 41 (**D**) cells. Individual data points (small grey dots) and biological replicate means (big colored dots) with SD are displayed. p values were calculated with nested one-way ANOVA with multiple comparisons. **E.** Quantification of CE levels in HeLa cells overexpressing EGFP (Ctrl) or VAT1-EGFP (WT) and treated with 170 μM CHO for 0, 2, 4, 8 and 18 h. For each condition, N = 3. Biological replicate means with SD are displayed. p values were calculated with two-way ANOVA with multiple comparisons.

We also examined how these VAT1 constructs influenced total LD area when stimulated with OA to produce TG (Figure 5C, D). In contrast to CHO-stimulated cells, VAT1-EGFP overexpression did not significantly alter total LD area in OA-stimulated cells compared to control (LD area ∼0.183 μm^2^ for EGFP vs 0.217 μm^2^ for VAT1-EGFP, p=0.8975). Moreover, there were no statistical differences in the normalized total LD area between VAT1-EGFP WT and any of the VAT1-EGFP mutants (Figure 5C, D).

Because VAT1 overexpression could influence LD lipid stores, we next examined how VAT1 affected cellular CE levels. We performed a cholesterol pulse experiment in which we overexpressed VAT1-EGFP in HeLa cells treated with CHO, followed by cell collection at 0 h, 2 h, 4 h, 8 h, or 18 h timepoints to measure CE. CE levels at 0 h were similar in EGFP control and VAT1-EGFP overexpressing cells. However, CE levels trended upward in VAT1-EGFP expressing cells over time, with CE levels being ∼2-fold higher in VAT1-EGFP overexpressing cells by the 18 h timepoint (∼0.33 μg of CE per mg of wet cell mass for VAT1-EGFP, versus ∼0.15 μg of CE per mg of wet cell mass for control EGFP alone cells, p=0.0013) (Figure 5E). Altogether, this suggests VAT1 overexpression promotes CE storage in LDs during periods of active CE lipogenesis, supporting a model where VAT1 directly influences lipid dynamics in LC-phase LDs.

### VAT1 knockdown blunts LD mobilization and macrophage activation responses

Because VAT1 could influence lipid storage when overexpressed in HeLa cells, we next investigated its role in the LD metabolism of macrophages, myeloid cells where lipid storage has biological implications for immunometabolism and atherogenesis. We hypothesized that macrophages would benefit from encoding a protein like VAT1 that could promote lipid dynamics at CE-rich LDs. For this, we leveraged RAW 264.7 cells to test whether VAT1 influenced LD stores during immune activation. Upon bacterial or viral particle stimulation, monocyte/macrophage cells undergo pro-inflammatory transcriptional activation and cellular reprogramming to fight infection^42,43^. This macrophage activation coincides with cycles of lipid mobilization and storage to support the bioenergetics of inflammatory signalling^43^. To determine whether VAT1 influenced such immunometabolism responses, we examined how VAT1 depletion affected RAW 264.7 cells exposed to lipopolysaccharide (LPS) – a commonly used immune response inducer.

To begin, we used siRNA depletion to knockdown (KD) VAT1 in RAW 264.7 cells (Figure 6A, B). After validating VAT1 KD (∼82 % reduction in protein signal by western blot, p=0.0101), we treated control (siCtrl) or siVAT1 RAW 264.7 cells with LPS for 0 h, 3 h or 8 h, followed by cell fixation and LD staining with LipiBlue (Figure 6C). In siCtrl cells, LPS addition (1 μg/ml) resulted in reduction of total LD area normalized to cell area over the first few hours of LPS exposure (Figure 6D, E). In contrast, VAT1-depleted cells did not exhibit this LD loss. Instead, total LD area slightly increased with prolonged LPS exposure (Figure 6D, E), suggesting VAT1 was required for some aspect of LD lipid mobilization.

**Figure 6.**
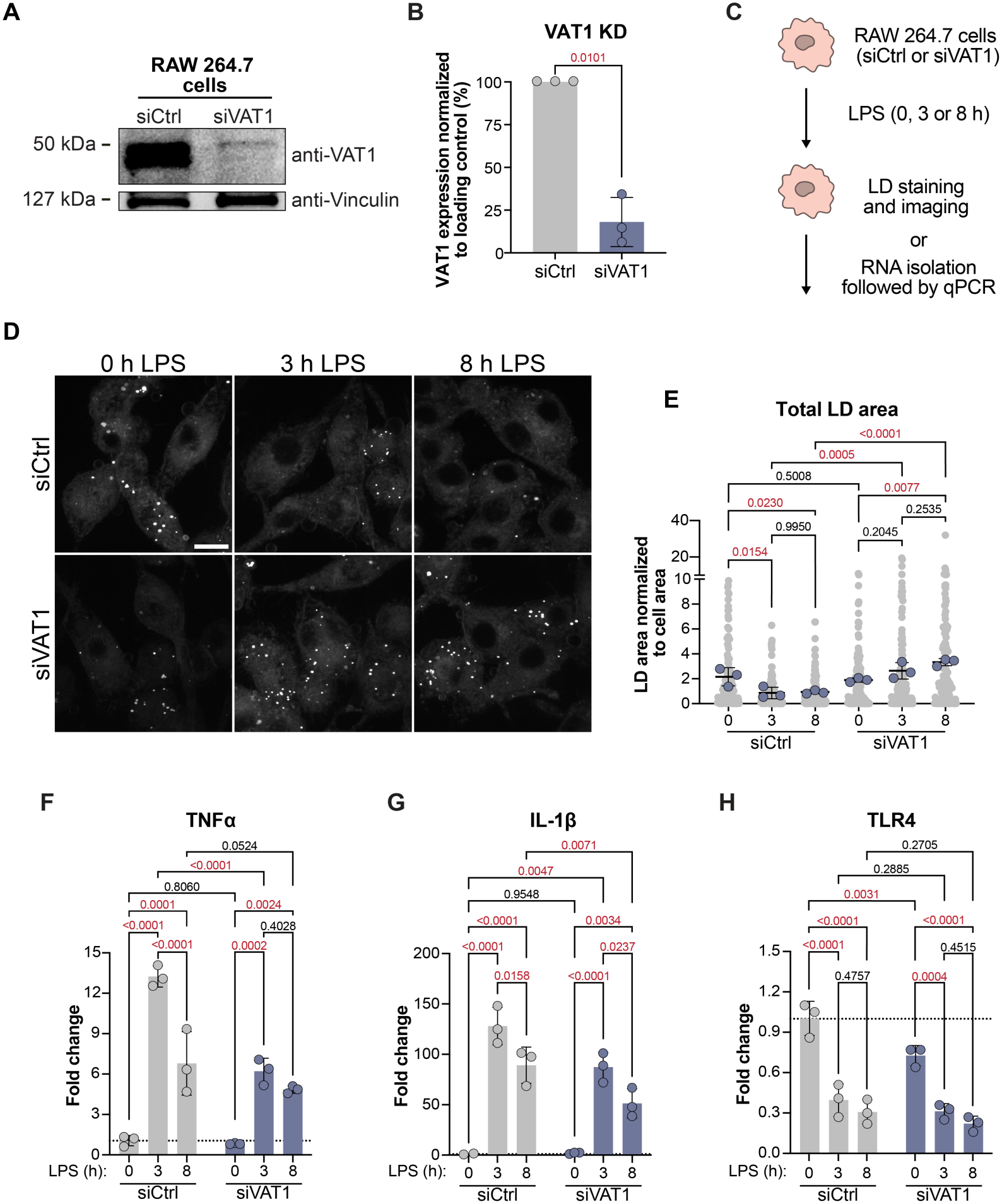
VAT1 depletion blunts LD mobilization and immune signalling in LPS-activated RAW 264.7 cells. **A.** Representative western blot showing VAT1 knockdown (KD) in RAW 264.7 cells after 72 h of siRNA treatment. **B.** Quantification of a 72 h VAT1 KD in RAW 264.7 cells compared to siCtrl transfection. For each condition, N (biological replicate) = 3. Biological replicate means with SD are displayed. p value was calculated with Welch’s unpaired t test. **C.** Schematic of the experimental setup for LPS-activation of siCtrl or siVAT1 transfected RAW 264.7 cells, and subsequent measurements of total LD area or the expression levels of immune factors by qPCR. **D.** Confocal images of siCtrl or siVAT1 transfected RAW 264.7 cells treated with 1 μg/ml LPS for 0 h, 3 h, or 8 h, fixed and stained with LipiBlue. Scale bar: 10 μm. **E.** Quantification of total LD area in RAW 264.7 cells shown in Panel D. For each condition, N = 3, n (technical replicate) = 40 cells. Individual data points (small grey dots) and biological replicate means (big colored dots) with SD are displayed. p values were calculated with two-way ANOVA with multiple comparisons. **F-H.** qPCR measurements of TNFα (**F**), IL-1β (**G**) and TLR4 (**H**) expression levels in RAW 264.7 cells transfected with siCtrl or siVAT1 and treated with LPS for 0 h, 3 h, or 8 h prior to cell collection. For each condition, N = 3. Biological replicate means with SD are displayed. Dotted lines mark expression level of given factor in siCtrl RAW 264.7 cells not exposed to the LPS (0 h LPS). p values were calculated with two-way ANOVA with multiple comparisons.

We next examined how VAT1 loss affected transcript levels of immune signalling factors in RAW 264.7 cells following LPS addition^44^. We treated siCtrl or siVAT1 RAW 264.7 cells again with 1 μg/ml LPS for 0 h, 3 h or 8 h, and isolated RNA for qPCR analysis (Figure 6 C, F-H). As expected, LPS treatment in control cells elevated the expression of canonical immune signalling factors including TNFα (for 0 h vs 3 h LPS, ∼13-fold higher signal, p=<0,0001; for 0 h vs 8 h LPS, ∼7-fold higher signal p=0.001) and IL-1β (for 0 h vs 3 h LPS, ∼128-fold higher signal, p=<0.0001; for 0 h vs 8 h LPS, ∼89-fold higher signal, p=<0.0001) (Figure 6F, G). We also found decreased TLR4 levels (for 0 h vs 3 h LPS, ∼3-fold lower signal, p=<0.0001; for 0 h vs 8 h LPS, ∼3.5-fold lower signal, p=<0.0001) (Figure 6H). The observed lower level of TLR4 could be due to a protective negative feedback loop preventing hyper-inflammation in cells, though this requires additional investigation^45,46^. Strikingly, each of these immune transcript patterns were blunted in siVAT1 cells (Figure 6F-H). Collectively, this suggests that VAT1 depletion alters some aspect of LPS-induced immune transcriptional responses in RAW 264.7 cells.

### VAT1 expression increases in human PBMCs after pro-atherogenic stimuli such as influenza or oxidized lipoprotein

Defects in immune cell lipid mobilization can give rise to atherogenic foam cell formation^47,48^. Given that VAT1 loss appeared to alter lipid mobilization in LPS stimulated RAW 264.7 cells, we next investigated whether VAT1 depletion would influence lipid stores in the context of atherogenesis. Because human macrophages in vasculature are not easily accessible, we leveraged an established *ex vivo* mechanistic atherogenesis assay in which human immune cells can be stimulated with immune activators, including proatherogenic stimuli such as H1N1 influenza virus or oxidized LDL (LDLox)^49–51^. In this assay, peripheral blood mononuclear cells (PBMCs) are added to a collagen matrix containing endothelial cells, undergo transendothelial migration (TEM) over 4 hours after exposure to plasma and/or virus or lipids, and then become foam cells over next 48 hours inside the collagen gel. Cells are then isolated and examined by flow cytometry for TEM and neutral lipid storage via BODIPY staining, which can indicate foam-cell like LD accumulation^51^ (Figure 7A).

**Figure 7.**
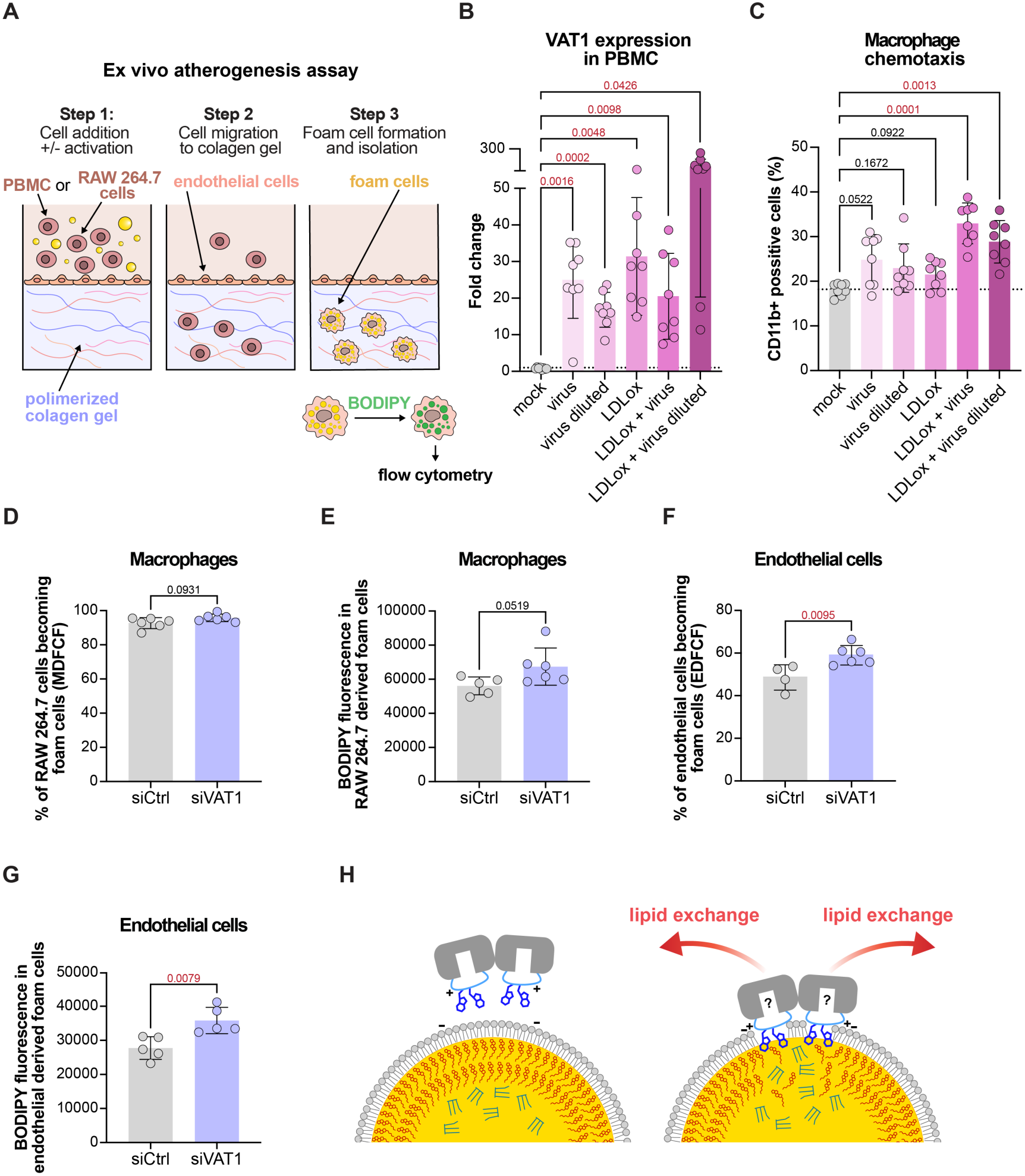
VAT1 is overexpressed in immune activated primary human monocytes, and its loss promotes foam cell formation in RAW 264.7 and endothelial cells. **A.** Schematic of *ex vivo* atherogenesis assay. Step 1: Peripheral blood mononuclear cells (PBMC) or RAW 264.7 cells are added to the chamber accommodating a single layer of endothelial cells growing on collagen gel mimicking the vascular wall. Cells can (but do not need to) be activated with atherogenic factors like influenza particles or/and oxidized LDL (LDLox). Step 2: Cells migrate to the collagen gel within 1 h (RAW 264.7 cells) or 4 h (PBMC) after addition to the chamber. Non-migrated cells are removed. Step 3: Following 24 h (RAW 264.7 cells) or up to 48 h (PBMC) incubation, cells are isolated from the collagen gel and tested for foam cells feature and accumulation of the neutral lipids (using BODIPY and flow cytometry). **B.** qPCR measurements of VAT1 expression in primary human monocytes either not activated (mock) or activated with influenza virus particles and/or with LDLox. For each condition, N (biological replicates) = 8. Biological replicate means (colored dots) with SD are displayed. Dotted line marks expression level of VAT1 in mock. p values were calculated with Brown-Forsythe and Weltch ANOVA tests with multiple comparisons. **C.** Quantification of macrophage chemotaxis measured as a count of CD11b+ positive cells. Measurements were done in primary human monocytes under the same conditions as in Panel B. For each condition, N = 8. Biological replicates means with SD are displayed. Dotted line marks the expression level of CD11b+ in mock. p values were calculated with Brown-Forsythe and Weltch ANOVA tests with multiple comparisons. **D, F.** Measurements of % of RAW 264.7 (**D**) and endothelial (**F**) cells that became foam cells in collagen gel in *ex vivo* atherogenesis assay. For siCtrl N = 6 (D) and 4 (F). For siVAT1 N = 6 (D and F). Biological replicates means with SD are displayed. p values were calculated with the Mann-Whitney test. **E, G.** Neutral lipid signal measured with BODIPY in RAW 264.7 (**E**) and endothelial (**G**) cells that became foam cells in collagen gel in *ex vivo* atherogenesis assay. For siCtrl N = 5 (E and G). For siVAT1 N = 6 (E) and 5 (G). Biological replicate means with SD are displayed. p values were calculated with the Mann-Whitney test. **H.** Schematic of the model in which VAT1 enriches on CE-rich LDs and promotes lipid exchange by local interaction with TG molecules and disruption of the CE LC phase.

To begin, we queried whether VAT1 expression would be elevated by conditions that stimulate atherogenesis. We added PBMCs to the *ex vivo* atherogenesis assay and exposed them to either H1N1 influenza virus (dose-dependent exposures with different virus dilutions), LDLox, or a mixture of both activators. We found that influenza and LDLox both dramatically increased VAT1 gene expression in cells that underwent TEM in collagen gels over 48 hours (on average mock vs virus: 25-fold higher signal, p=0.0016; mock vs diluted virus: 17-fold higher signal, p=0.0002; mock vs LDLox: 31-fold higher signal, p=0.0048; mock vs LDLox + virus: 20-fold higher signal, p=0.0098; mock vs LDLox + diluted virus: 102-fold higher signal, p=0.0426) (Figure 7B). Influenza infection and LDLox also increased chemotaxis of cells - an atherogenic signature, measured as a % of CD11b+ positive cells isolated from collagen gel (on average mock vs virus: 1.4-fold higher signal, p=0.0522; mock vs LDLox: 1.2-fold higher signal, p=0.0922). Interestingly, combined exposures of both influenza and LDLox had additive proatherogenic effects on cell migration (mock vs LDLox + virus: 1.8-fold higher signal, p=0.0001; mock vs LDLox + diluted virus: 1.6-fold higher signal, p=0.0013) (Figure 7C). Collectively, this suggested VAT1 expression increases during pro-atherogenic and proinflammatory activation of human primary monocytes after H1N1 and/or LDLox exposure.

### VAT1 depletion increases lipid storage and foam cell formation in an *ex vivo* vascular assay

Since VAT1 loss altered LD lipid mobilization in LPS-activated RAW 264.7 cells, we next examined how VAT1 depletion impacted LD lipid stores in the *ex vivo* atherogenesis assay. Importantly, aberrant lipid storage can lead to foam cell formation not only in macrophages (known as monocyte-derived foam cell formation, MDFCF), but also in neighbouring endothelial cells (known as endothelial-derived foam cell formation, EDFCF), driving atherosclerosis^52^. We added siCtrl or siVAT1 RAW 264.7 cells to the assay chamber, following 1 h incubation in healthy human plasma. After 24 h, we extracted RAW 264.7 and endothelial cells from the collagen gel, stained them with the neutral lipid dye BODIPY, and measured BODIPY signal by flow cytometry (Figure 7A, D-G). VAT1-depleted RAW 264.7 cells displayed a modest but detectable elevation in BODIPY staining, suggesting alterations in lipid storage (Figure 7D, E). Notably, isolated human endothelial cells also displayed increased BODIPY signal, with a ∼1.2-fold higher EDFCF foam cell count (p=0.0095), and 1.3-fold increased LD signal (p=0.0079) (Figure 7F, G). This suggests that VAT1 loss in RAW 264.7 cells not only impacted lipid storage in these cells, but also in neighbouring endothelial cells, potentially through extracellular signalling, though additional studies are needed.

Collectively, these experiments show that VAT1 loss alters LD accumulation in macrophages either in context of LPS-stimulation or an *ex vivo* atherogenesis assay. Our data support a potential atheroprotective role of VAT1, where VAT1 promotes LD lipid mobilization. We speculate that VAT1 supports LD lipid dynamics through its deep insertion into the LD surface, promoting access to LD neutral lipids(Figure 7H). In support of this model, elevated VAT1 was observed in the blood of patients with a decreased risk of developing high-risk cardiovascular plaques^36^. The physiological relevance of these findings will be the subject of future studies.

## Discussion

As neutral lipid depots LDs store excess cholesterol to prevent its lipotoxic accumulation, commonly observed in cardiovascular diseases^53^. However, excess CE accumulation gives rise to liquid-crystalline CE-rich LD, presenting cells with the challenge of maintaining lipid accessibility for biological processes. Given the large CE loads stored by these cells, macrophages require molecular players to modulate lipid dynamics of CE-rich LDs. To identify such players, we generated LDs with distinct TG or CE lipid compositions and examined their proteomes. We initially applied our system to HeLa cells, focusing on how LD lipid composition influences the biophysical phase properties and sizes of LDs. We found that CE-rich LDs were uniform in size, and typically smaller compared to TG-rich LDs, suggesting the rigid CE lattice of LC-phase LDs may inhibit lipid storage and growth. We then applied this system to macrophage-like RAW 264.7 cells, which feature active lipid metabolism and the need to store large quantities of CE and TG to fuel immune related functions. Proteomics of isolated LDs revealed VAT1, which we found to be enriched on CE-rich LDs. Mechanistically, we found that VAT1 stably associates with LDs via a stepwise engagement involving both electrostatic surface interactions as well as hydrophobic residues in its loop region that deeply insert into the LD. In the context of macrophage, we found VAT1 loss disturbs lipid mobilization, promoting foam cell like signatures in a potentially atherogenic manner. This supports a model where VAT1 functions in an atheroprotective manner preventing aberrant CE accumulation in macrophages.

With our LD analysis in HeLa cells, we encountered a few unexpected findings. First, we observed that even in standard cell culture medium (DMEM + 10 % FBS) cells exhibit many LC-phase CE-rich LDs (Maltese cross positive) LDs. This indicates that a common cell culturing condition for many labs generates liquid-crystalline LDs. Next, we found LD size was influenced by its neutral lipid composition. CE-rich LC-phase LDs were generally small and uniform, but could be expanded by providing OA that stimulated TG biosynthesis. This supports a model where CE-rich LD are mechanically rigid, and may resist lipid loading and size expansion as is seen with the Oswald ripening of TG-rich LDs. We propose that an excess of TG, which could dissolve the liquid-crystalline CE and enable LD ripening, is required for CE-rich LD size expansion, which has also been recently proposed elsewhere in elegant studies^8^. In support of this, co-treatment with both OA and CHO leads to more heterogenous LDs with fewer Maltese cross-positive LDs. Additionally, lipidomics on isolated LDs from HeLa cells revealed distinctions between CE-rich and TG-rich LDs based on their TG acyl chain saturation profiles. In general TG-rich LDs displayed more PUFA TGs, whereas CE-rich LDs contained a small amount of MUFA and saturated TGs. Further analyses are necessary to investigate if these changes in the LD lipidome are cell type specific, or can be applied to other cell types.

Proteomics on CE- and TG-rich LDs from RAW 264.7 cells identified 1162 proteins (after normalisation), of which surprisingly ∼84 % (976) where present on both LD types. Although the majority of the LD proteomes are shared between TG and CE-rich LDs, individual protein abundances varied greatly between the different LDs. One example was canonical LD protein PLIN2, which abundance on TG-rich LDs was ∼27-fold higher compared to CE-rich LDs. PLIN2 can serve a protective role from LD autophagy in hepatocytes, and can regulate polarization and lipid metabolism in macrophages^54,55^. This difference in PLIN2 abundance on CE- versus TG-rich LDs suggests differences in PLIN2 targeting or stabilization on different LDs. In contrast, VAT1 was detected more on CE-rich LDs, and our subsequent imaging and FRAP experiments support VAT1 enrichment on this LD subtype.

Previous studies indicate that VAT1 can act as a lipid transporter *in vitro* in a manner requiring its loop region and W318 and W319 for liposome docking^32^. We also find these W residues to be necessary for LD association, and our MD simulation and mutagenesis work indicate that VAT1 LD association involves stepwise LD docking, beginning with electrostatic interactions on the LD monolayer, followed by insertion of hydrophobic residues along the VAT1 loop region. Surprisingly, VAT1 undergoes hinge like conformational changes upon LD docking that promote the deep insertion of its loop region into the LD interior, providing access for VAT1 to the LD neutral lipids. We hypothesize this insertion may locally rearrange the LC lattice of CE-rich LDs, providing opportunities for lipids to enter into the VAT1 lipid binding pocket, or potentially be presented to other LD surface proteins like lipases. In support of this model, VAT1 depletion perturbs LD mobilization during LPS stimulation, and promotes signatures of foam cell formation.

Our observations also indicate that VAT1 influences immune responses following immune cell activation. For example, VAT1 knockdown in LPS-activated RAW 264.7 cells disrupted expression of pro-inflammatory factors including TNFα, IL-1β, and TLR4, consistent with a supportive role of VAT1 in immune signalling, potentially through LD lipid mobilization. Given that RAW 264.7 cells are macrophage-like cells, which can become foam cells in pathophysiological conditions, we also explored a potential role of VAT1 in an established atherogenesis model. Indeed, VAT1 depleted RAW 264.7 cells displayed enhanced LD storage, additionally promoting lipid storage in neighbouring endothelial cells. Collectively, our data support an atheroprotective role for VAT1, where VAT1 depleted cells are unable to properly mobilize lipids from CE-laden LDs, causing lipotoxic lipid buildup that supports foam cell formation (Figure 7H). Further studies are required to investigate this in the context of cardiovascular diseases.

## Acknowledgments

We thank J. Friedman, W. Prinz, and D. Nicastro (UT Southwestern Medical Center, Dallas, TX, USA) for valuable feedback that guided aspects of this study. We thank A. Lemoff (UT Southwestern Medical Center Proteomics Core Facility, Dallas, TX, USA), and Phoebe Doss (UT Southwestern Medical Center Electron Microscopy Facility Center). We also thank P. Wydorski, K. Gov, and R. Banerjee for assistance with experimental design. WMH and his group are supported by grants GM119768 and DK126887. TK is supported by grant R01AG059501. JAO is supported by grant R01DK149096. The MD simulation work was supported by the National Science Foundation CAREER Award under grant 2341008 with computational resources provided by Anton 3 (grant MCB210016P) at the Pittsburgh Supercomputing Center (PSC) through grant 1R24GM154042 from the National Institutes of Health (note the Anton 3 machine at PSC is made available by D. E. Shaw Research), Expanse through the San Diego Supercomputer through the Center Advanced Cyberinfrastructure Coordination Ecosystem (ACCESS) Program (allocation MCB200018) supported by the NSF (grants 2138259, 2138286, 2138307, 2137603, and 2138296), as well as the Center for High-Performance Computing (CHPC) at the University of Utah. Work in UTSW Medical Center Quantitative Light Microscopy Core, a Shared Resource of the Harold C. Simmons Comprehensive Cancer Center is supported in part by 1P30 CA142543-01 and 1S10 OD028630-01.

## Author contributions

AB and WMH initialized the study. AB designed, conducted, and analysed cell-based experiments. IC performed lipidomics experiments and AB analysed lipidomics and proteomics datasets. HKGD and JS performed and analysed molecular dynamics simulations studies. M. Mitakidis and TK performed and analysed ex vivo atherogenesis studies. M. Mettlen contributed to the design and analysis of microscopy experiments. ML, JAO, JM contributed to the interpretation of the study. WMH, JS, and TK supervised the study. A.B. and W.M.H wrote the original draft of the manuscript. All authors contributed to writing and editing final version of the manuscript. All authors read and approved the final version of the manuscript.

## Declaration of generative AI and AI-assisted technologies in the manuscript preparation process

No AI was used during the preparation of this manuscript.

## Methods

### Mammalian cell culture

HeLa cells (kindly provided by Jonathan Friedman Lab, University of Texas Medical Center, Dallas, TX, USA) and RAW 264.7 cells (kindly provided by Jen Liou Lab, University of Texas Medical Center, Dallas, TX, USA) were cultured in high glucose DMEM (Sigma-Aldrich D5796) supplemented with 10 % heat-activated fetal bovine serum (FBS) (Sigma-Aldrich F4135), 1 % penicillin-streptomycin (pen/strep) (Sigma-Aldrich P4333), and 25 mM HEPES (Sigma-Aldrich H0887) (hereafter referred to as a *standard cell culture medium*). Cells were grown in the incubator at 37°C and 5 % CO_2_ with saturating humidity. The cells were passaged at ∼ 90 % confluency using 0.25 % trypsin-EDTA (Sigma-Aldrich T4049) and DPBS (Sigma-Aldrich D8537) (HeLa cells), or cell scraper (RAW 264.7 cells). Cells were tested regularly for mycoplasma using standard PCR protocol and mycoplasma specific oligonucleotides (5’-CCGCGGTAATACATAGGTCGC-3’, 5’-CACCATCTGTCACTCTGTTAACC-3’). All experiments were conducted on cells before reaching 20^th^ passage.

### Cell culture treatments

#### CHO treatment

To make CE-rich LD inducing medium, 800 µl of 31.25 mM cholesterol (Sigma-Aldrich C8667) (diluted in 100 % ethanol at 65°C) was mixed with 4200 µl of 50 mg/ml methyl-β-cyclodextrin (Sigma-Aldrich C4555) (diluted in Milli-Q water at 30°C) to make a stock solution of 5 mM cholesterol conjugated with methyl-β-cyclodextrin. The stock solution was next filtered using 0.22 µm filter and diluted (to the final cholesterol concentration of 170 µM) in high glucose DMEM without serum. The medium was then added to the cells for 18 h (unless otherwise specified).

#### OA treatment

To make TG-rich LD inducing medium, free fatty acid BSA (Sigma-Aldrich A8806) was dissolved in the high glucose DMEM without serum to a final concentration of 100 µM. Next, the medium was filtered using 0.22 µm filter, and 1 M oleic acid (Sigma-Aldrich O1008) (diluted in 100% ethanol) was added to the medium to the final concentration of 500 µM. The medium was then sonicated overnight to conjugate BSA with oleic acid, and administrated to the cells for 18 h. *<u>1:1 OA:CHO treatment</u>*: To make a CE- and TG-rich LD inducing medium, CHO and OA media were prepared separately as described above (to the final cholesterol/oleic acid concentration of 500 µM). Next equal volumes of CHO and OA media was mixed together (resulting in the final cholesterol/oleic acid concentration of 250 µM) and added to the cells for 18 h. *<u>LPS treatment</u>*: eBioscience™ Lipopolysaccharide (LPS) Solution (500X) (Invitrogen 00-4976-93) was diluted in standard cell culture medium to a final LPS concentration of 1 µg/ml. Medium was then added to the RAW 264.7 cells for 3 h or 8 h.

### DNA transfection

DNA transfections in HeLa cells were performed using Lipofectamine 3000 (Thermo Fisher L3000015) and OPTI-MEM® I (1X) Reduced Serum Medium (Gibco 31-985-062). Briefly, 18 h prior transfection, HeLa cells were seeded onto wells of a 6-well plate (150K cells per well) and cultured overnight in the standard cell culture medium. Next day, DNA (500 ng) and p3000 (1 µl) were diluted in OPTI-MEM (125 µl), and incubated for 5 min. Lipofectamine 3000 (1 µl) was diluted in OPTI-MEM (125 µl) in a separate Eppendorf tube. After 5 min, DNA/p3000 complex was added to the Lipofectamine 3000 and incubated for 15 min. In the meantime, cell culture medium was replaced with 2 ml of fresh standard cell culture medium per well. After 15 min, DNA/p3000/Lipofectamine 3000 mixture was added dropwise to the cells (to the final DNA concentration of 250 ng per 1 ml of medium). Medium was replaced to fresh standard cell culture medium after 6 h and 24 h from transfection. If performed together with LD induction, CHO/OA medium (prepared as described above) was added to the cells 30 h after DNA transfection.

### siRNA transfection

siRNA transfections in RAW 264.7 cells were performed using HiPerFect Transfection Reagent (Qiagen 301705) and high glucose DMEM without serum. In short, 18 h prior transfection, RAW 264.7 cells were seeded onto wells of a 6-well plate (1M cells per well) and cultured overnight in a standard cell culture medium. Next day, siRNA (2.5 µl of 10 µM stock) and Qiagen reagent (30 µl) were diluted in high glucose DMEM without serum (500 µl) and incubated for 10 min. In the meantime, cell culture medium was replaced with 0.5 ml of fresh standard cell culture medium per well. After 10 min, siRNA/Qiagen reagent mixture was added dropwise to the cells (to a final siRNA concentration of 10 nM). After 6 h, additional 1.5 ml of fresh standard cell culture medium was added to transfection wells. Next day, the medium was replaced with a fresh standard cell culture medium. In LPS stimulation experiments, LPS was administered to RAW 264.7 cells 48 - 56 h after siRNA transfection. For VAT1 knockdown, Accell Mouse Vat1 siRNA SMARTpool (Dharmacon E-043290-00-0005) was used against following sequences: 5’-CUUCUGAGCUUGGAUUAGA-3’, 5’-CCUUGCUGGUCAAUUAUAU-3’, 5’-CCAUGACCUUUGAAGAAGC-3’, 5’-CGACUGACUAUGUGGACGA-3’. For negative control, Silencer Select Negative Control siRNA no.1 (Thermo Fisher 4390843) was used.

### Expression plasmids generation

siRNA resistant mouse VAT1 (WT, W318A_W319A, and K308_R309_R316A) gene blocks were synthesized using Twist Bioscience, and cloned into pEGFP-N2 (Clontech) using BamHI (NEB R3136L) and XhoI (NEB R0146L) restriction enzymes and NEBuilder HiFi DNA assembly reaction mix (NEB M5520AA) and producer’s protocol. To generate VAT1 N185A mutant, single site directed mutagenesis was performed using whole plasmid (siRNA resistant mouse VAT1-EGFP WT) PCR amplification with following primers: 5′-CTGGTAGCGTACATCACCGCCTACATGGTTCTCTTT-3’ (forward) and 5′-TGATGTACGCTACCAGTAACGCAGCAGCCTCTTC-3’ (reverse). Dhrs3 gene was amplified from cDNA clone (acquired from Human cDNA Clones Collection of McDermott Center Sequencing Core at University of Texas Southwestern Medical Center, Dallas, TX, USA) using standard PCR amplification protocol and following primers: 5′-CCGCTAGCGCTACCGGACTCAGATCTCGAGATGGTGTGGAAACGGCTGGGCGC-3’ (forward), 5′-CTCACCATGGTGGCGACCGGCCGGTGGATCCATGTCCGCCCTTGAAAGTT-3’ (reverse). Dhrs3 cDNA was cloned into pEGFP-N2 using the same enzymes, reagents and techniques as described above. HiFi reaction products were transformed into high-efficiency competent *E.coli* (NEB C2987U), purified with ZymoPURE Plasmid Miniprep Kit (ZYMO RESEARCH D4210) and correct sequences were confirmed with whole plasmid sequencing service. Gene maps of generated plasmids are attached as a supplementary material.

### Immunofluorescence

To test endogenous VAT1 localization on LDs, RAW 264.7 cells (100K) were seeded onto 35 mm glass bottom dishes (Cellvis D35-14-1.5-N) 24 h prior CHO or OA treatments. To investigate VAT1 colocalization with Golgi, HeLa cells were seeded (150K) onto wells of 6 well plate, transfected with VAT1-EGFP WT and transferred onto 35 mm glass bottom dishes 6 h post transfection. 30 h post transfection, HeLa cells were treated with high glucose DMEM without serum (Ctrl), CHO or OA medium. After 18 h treatment, HeLa/RAW 264.7 cells were washed twice with DPBS at room temperature (RT), and fixed with 4 % paraformaldehyde in PBS for 15 min at RT. Next, cells were permeabilized with 0.5 % Triton X-100 in DPBS for 5 min, and washed 3 times for 5 min with DPBS. Blocking was performed using 3 % BSA (Sigma-Aldrich A3803) diluted in DPBS for 1 h at RT, following 3 washes for 5 min with DPBS. Next cells were incubated with primary antibody, following incubation with secondary antibody (each diluted in 3 % BSA in DPBS) for 1 h at RT. Cells were washed 3 times for 5 min with DPBS after each antibody incubation. Lastly, cells were stained with LD marker LipiBlue (DOJINDO LD01) diluted in DPBS (1:1000) for 30 min at RT in dark. After 30 min, dye solution was replaced with RT DPBS, and cells were stored at 4°C until imaged. Antibody dilutions: VAT1 Polyclonal Antibody (Invitrogen PA5-95877) 1:200, Gm130 Monoclonal Antibody (Invitrogen MA5-47668) 1:200, Alexa Fluor™ 488 Rabbit anti-Goat IgG (Heavy Chain) Superclonal™ Secondary Antibody (Invitrogen A27012) 1:500, Alexa Fluor™ 647, Donkey anti-Mouse IgG (H+L) Highly Cross-Adsorbed Secondary Antibody (Invitrogen A31571) 1:500.

### Light microscopy

Cells were imaged using Nikon TiE inverted confocal microscope equipped with Yokogawa CSU-W1 spinning disk, Hamamatsu ORCA-Fusion sCMOS camera, polarizer and analyzer filters (for polarized light microscopy), FRAP module, and Oko Labs environmental control with a stage top incubator (for live cell imaging at 37°C with 5 % CO_2_). Images were taken using 100x oil objective (NA=1.45) and lasers using 405 nm (LipiBlue), 488 nm (EGFP and EGFP-tagged proteins, endogenous VAT1), and 640 nm (Gm130) excitations wavelengths. Fixed cells were imaged as a 31 Z-stacks (0.2 µm) at RT with polarizer and analyzer set at a 90° angle to each other (for polarized light). For FRAP, cells were imaged at 37°C with 5 % CO_2_ in a time-lapse format, with a single image taken every 5 sec, and a photobleaching pulse of 0.1 ms.

### Correlative light-electron microscopy

For correlative light-electron microscopy HeLa cells were seeded onto 35 mm glass-bottom grided dishes (MatTek P35G-1.5-14-CGRD), following CHO or OA treatment for 18 h. Next, cells were imaged using polarized light microscopy (see details above) and selected cells positions were saved. Further processing of the samples was conducted in Electron Microscopy Core Facility at University of Texas Southwestern Medical Center (Dallas, TX, USA). Briefly, cells were fixed with 1 % glutaraldehyde, washed 3 times with water for 5 min, and gold enhanced with Gold Enhance Kit (Nanoprobes 2113) for 3 min. Next, cells were rinsed with 1 % sodium thiosulfate for 10 sec, followed by five 3 min washes with water, and five 5 min washes with 0.1 M sodium cacodylate buffer. Samples were then post fixed in 1 % osmium tetroxide and 1.5 % K3[Fe(CN)6] in 0.1 M sodium cacodylate buffer for 1 h at 4°C, following by water rinse and en bloc staining with 0.5 % aqueous uranyl acetate in 25 % methanol overnight at 4°C. After five water washes, specimens were stained with 0.02 M lead nitrate in 0.03 M L-aspartate acid in the oven heated to 60°C for 30 min. Next specimens were washed 5 times with water, and dehydrated with increasing concentration of ethanol, infiltrated with Embed-812 (Electron Microscopy Sciences 14900) resin and polymerized in the oven at 60°C overnight. Embed-812 discs were removed from MatTek plastic housing by submerging the dishes in the liquid nitrogen. Pieces of the disc were glued to blanks with super glue and blocks were sectioned with a diamond knife (Diatome) on a Leica Ultracut UCT (7) ultramicrotome (Leica Microsystems) and collected onto copper grids, and post stained if needed with 2 % uranyl acetate in water and lead citrate. Images were taken using JEOL JEM-1400 Plus transmission electron microscope equipped with AMT BIOSPRINT16M-ActiveVu mid mount CCD camera, and tungsten source operated at 120 kV.

### Lipid droplet isolation

For proteomics, LDs were isolated from RAW 264.7 cells grown on 8 confluent 15 cm dishes (per single treatment condition), treated with CHO, OA or high glucose DMEM without serum (control for background subtraction) for 18 h prior to cells collection. For lipidomics, LDs were isolated from HeLa cells grown on 2 confluent 10 cm dishes (per treatment condition) treated with CHO or OA for 18 h prior cell collection. LDs were isolated using the established aqueous-gradient centrifugation protocol^28^. Briefly, RAW 264.7 cells were washed twice with cold DPBS, collected using cell scraper and pelleted by centrifugation at 1, 000 x g for 5 min at 4°C. Next, cells were resuspended in 8 ml of buffer A (20 mM tricine and 250 mM sucrose, pH 7.8) supplemented with 0.2 mM PMSF (1:1000) and Halt™ Protease & Phosphatase Inhibitor Cocktail (100X) (Thermo Fisher 1861281), and keep on ice for 20 min. Cells were then homogenized by nitrogen decompression using cell disruption vessel (Parr Instrument Company 4639) at a pressure of 35 bar on ice for 15 min. After this time, homogenate was centrifuged at 3, 000 x g for 10 min at 4°C. Supernatant was transferred into SW 41 Ti tube (Beckman Coulter 344059), and buffer B (20 mM HEPES, 100 mM KCl, and 2 mM MgCl_2_, pH 7.4) was slowly loaded onto the top of the supernatant (filling the tube completely). Supernatant was then centrifuged at 180, 000 x g for 1 h at 4°C using ultracentrifuge and SW 41 Ti Trotor (Beckman Coulter 331362). Afterwards, the topmost white layer (LD fraction) was collected to a new Eppendorf tube and washed twice with buffer B by centrifugation at 21, 000g for 10 min at 4°C.

### Sample preparation for proteome analysis

Proteins were extracted from isolated LDs by mixing the isolated LD fraction with -20°C 100 % acetone in 1:6 ratio and leaving it overnight for protein precipitation at -80°C. Next day, the LD fraction was centrifuged at 21, 000 x g at 4°C for 10 min. Supernatant was removed, and the protein pellet was washed (by vortexing at low speed) 3 times, each time following centrifugation at 21, 000 x g for 10 min at 4°C. First wash was with 1 ml of -20°C 100 % acetone. Second wash was with 1 ml of 1:1 (v/v) -20°C 100 % acetone and -20°C 100 % diethyl ether. Third wash was with 1 ml of -20°C 100 % diethyl ether. Next, supernatant was removed and the protein pellet was air dried for 1 h. After this time, pellet was resuspended in 25 µl of LD buffer (2 % SDS, 1 M urea in DPBS) and heated up to 37°C for 1 h with frequent vortexing. Lastly, 25 µl of 2x Laemmli sample buffer (BIO-RAD 1610737) with BME and Halt™ Protease & Phosphatase Inhibitor Cocktail (100X) was added to the sample. Sample was then boiled at 95°C for 10 min, and stored at -80°C until further use.

### Mass spectrometry proteome analysis

Proteomics samples (prepared as described above) were thawed and run using pre-cast 10 % Mini-PROTEAN® TGX Stain-Free™ Protein Gels (BIO-RAD 4568034) for 25 min at 110 V. The gel was stained with Coomassie Brilliant Blue R250 (Fisher BP101-50) for 15 min, following destain with destain buffer (100 % acetic acid, 100 % methanol, and Milli-Q water in 1:5:4 v/v/v ratio) for 15 min on a rocker. Destain buffer was replaced few times until the gel was clear enough to identify the protein bands for subsequent isolation. Finally, destain buffer was replaced with Milli-Q water. Protein bands were diced into 1 mm cubes using sterile razor blades, and subsequently analyzed using mass spectrometry in the Proteomics Core Facility at University of Texas Southwestern Medical Center (Dallas, TX, USA).

For label free LC-MS/MS, samples were digested overnight with trypsin (Thermo 90059), and next subjected to reduction and alkylation with DTT and iodoacetamide (Sigma-Aldrich I1149). Solid phase extraction cleanup was done using an Oasis HLB plate (Waters 186001828BA), and resulting samples were injected onto an Orbitrap Fusion Lumos mass spectrometer coupled to an Ultimate 3000 RSLC-Nano liquid chromatography system. Next, samples were injected onto 75 μm (inner diameter), 75 cm long EASY-Spray column (Thermo ES905), and eluted with buffer B (80 % (v/v) ACN, 10 % (v/v) trifluoroethanol, and 0.1 % formic acid in water) over 90 min using 0 to 28 % gradient. Buffer A contained 2 % (v/v) ACN and 0.1% formic acid in water. Mass spectrometer was configurated to detect positively charged ions. Source voltage was set to 2.5 kV, and temperature of the ion transfer tube was set to 300°C. MS scans were acquired at 120, 000 resolution with up to 10 MS/MS spectra obtained for each full spectrum acquired using higher energy collisional dissociation (HDC) for ions charged from +2 to +7. Dynamic exclusion was set for 25 sec after ion was selected for fragmentation. To analyze raw MS data files Proteome Discoverer v3.0 (Thermo) was used. Peptide identification was performed using Sequest HT searching against the mouse reviewed protein database from UniProt. Precursor and fragment tolerances of 10 ppm and 0.6 Da were specified, and 3 missed cleavages were allowed. Carbamidomethylation of Cys (+57.021 Da) was set as a fixed modification, with oxidation of Met (+15.995 Da) set as a variable modification. The false-discovery rate (FDR) cutoff was set to 1 % for all peptides and peptide spectrum matches. FDR was determined using the Percolator node within Proteome Discoverer. Peptide abundances were based on MS peak intensities. Proteomics results were then analyzed using Microsoft Excel software. Data were normalized by the average total protein abundance in OA-induced LD sample (OA) and by the molecular weight of detected proteins. Missing values were set to 0. To subtract background signal (coming from cytosolic and ER proteins) we used topmost layer isolated from cells treated with high glucose DMEM without serum (DMEM), where there were no or little LDs. Moreover, we only analyzed hits detected in at least two of three biological replicates, and excluded all proteins whose average abundance (from all three replicates) in DMEM sample was higher than the experimental cut-off. For this, the cutoff was set to 75 % of the maximum average abundance for a given protein between experimental conditions. This led to a remaining group of 1162 proteins, from which 16 were specific for CHO-induced LDs (CHO), and 170 for OA-induced LDs. 976 proteins were shared between CE- and TG-rich LDs. For GO term analysis (performed using PANGEA) averaged protein abundances in CHO were divided by the averaged protein abundances in OA (and the opposite) resulting in a fold change values. Only proteins with a fold change higher than 1.5 were analyzed for enriched processes.

### Thin-layer chromatography

Biochemical analysis of neutral lipids was performed using thin-layer chromatography (TLC). To measure CE and TG levels in HeLa cells upon CHO or OA treatments, cells were seeded 24 h prior the treatments onto 10 cm dishes at ∼ 70 % confluency. To measure CE levels in VAT1 overexpressing HeLa cells, cells were seeded onto wells of a 6-well plate (150K cells per well) 18 h prior DNA transfection. Cells were collected by washing them twice with cold DPBS, and scraping them to the Eppendorf tubes. Cells were collected 18 h post OA or CHO treatments, and 30 – 48 h post transfection (if applicable). Lipids were extracted from cells using the established protocol adapted from Bligh and Dyer^56^. Briefly, cell pellets were weighted and lysed by vortexing them with 1) chloroform (volume of 2x cell pellet weight), 2) methanol (volume of 4x cell pellet weight), 3) chloroform (volume of 2x cell pellet weight), and 4) 500 mM NaCl in 0.5 % acetic acid (volume of 2x cell pellet weight). Next, cell lysates were centrifuged at 1, 500 x g at 4°C for 15 min, and the bottom chloroform layer (with dissolved lipids) was recovered. The lipid layer was then dried using argon gas and resuspended in chloroform to a final concentration normalized by the initial cell pellet weight (1 µl of chloroform per 0.5 mg of wet cell pellet). Extracted lipids, together with serially diluted neutral lipid standard (containing 0.25 µg/µl of CE, 0.2 µg/µl of TG, 0.15 µg/µl of free fatty acids and 0.35 µg/µl of free cholesterol) were loaded onto a silica plate (Sigma-Aldrich 1057210001) and separated using neutral lipid solvent containing hexane, diethyl ether, and acetic acid (80:20:1, v/v/v) for ∼ 45 min. Next, TLC plate was air dried for 5 min, sprayed with 3 % copper (II) acetate in 8 % phosphoric acid and incubated in the oven at 145°C for 30 min to develop the bands for imaging. Neutral lipids band intensities were analysed using Fiji/ImageJ software, and lipids concentrations were quantified from the standard curve generated from neutral lipids standard mixture using Microsoft Excel.

### Mass spectrometry analysis of lipid composition

Lipids from freshly isolated LDs were extracted using MTBE method^57^. Samples were suspended in 1 ml of methanol, mixed with 0.1 % HCl (diluted in methanol), and pipetted into a silanized-glass tubes (16x100 mm) with PTFE-lined caps (Fisher Scientific, Pittsburg, PA). Next, 2 ml of MTBE and 1 ml of PBS were added, following vigorous vortexing after each addition. The samples were then centrifuged at 3, 500 x g for 5 min, and the resulting upper layers were collected into fresh silanized tubes. The solvent was evaporated under nitrogen gas. After evaporation, 20 µl of 1:5 diluted Splash II Lipidomics Mass Spec Standard (Avanti Research A83709) was added to each tube, and the lipids were resuspended in 500 µl of 3:1 methanol:DCM solution. LC-MS/MS was conducted using a Shimadzu LC system equipped with a SCIEX Triple quad 6500+ mass spectrometer on MRM mode. *<u>Phospholipids</u>* were chromatographically separated using a HILIC chromatography on Phenomenex Luna NH2 (150 mm x 2.0 mm) 5 µm column. Mobile phase A: 9:1 acetonitrile:dichloromethane (v/v) and mobile phase B: 1:1 acetonitrile:water (v/v) + 20 mM ammonium acetate. The column was maintained at 35°C with a constant flow rate of 0.4 ml/min, and the injection volume was 5 µl. After injection, the percentage of buffer B was maintained at 5 for 1.5 min, then it was gradually increased to 10, 20, and 70 % at 1.6 min, 10 min, and 15 min respectively. The B percentage was kept constant at 70 % for 5 min, and then brought down to 5 % at 20.1 min. The chromatographic run was completed at 25 min after a re-equilibration period at 5 % of buffer B. Mass spectrometer settings were as follows: ion source gas 1 (50 psi); ion source gas 2 (55 psi); CAD gas (9 psi); curtain gas (30 psi); source temperature (300°C); ion spray voltage for positive ion mode (5, 500 kV); negative ion mode (4, 500 kV). All the phospholipids other than Phosphatidylcholine (PC) were detected in negative ion mode having the deprotonated ion ([-H]) as the precursor ion and the fragment corresponds to the fatty acid. PCs were detected as their formate adduct with same fragmentation pattern. *<u>Neutral lipids</u>* were separated using reversed phase chromatography on an Agilent Poroshell 120 EC-C18 (150 mm x 2.1 mm) 2.7 µm column. Mobile phase A was 1:1 acetonitrile:water (v/v) + 20 mM ammonium acetate and B was 9:1 isopropanol: acetonitrile + 5 mM ammonium acetate. The column was maintained at 40°C with a constant flow rate of 0.4 ml/min, and the injection volume was 5 µl. The mobile phase B gradient went as follows: from 0 to 0.5 min – 20 %; 0.5 to 2 min – 20 to 70 %; 2 to 15 min – 70 to 100 %; 15 to 20 min – maintained at 100 %; 20 to 20.1 min – 100 to 20 %; 20.1 to 25 min – maintained at 20 %. The mass spectrometer was set to: ion source gas 1 (20 psi); ion source gas 2 (50 psi); CAD gas (9 psi); curtain gas (30 psi); source temperature (250°C); ion spray voltage (5, 500 kV). Both TGs and DAGs were detected as their ammonium adducts in the positive ion mode and fragmented by the neutral loss of fatty acids. Mass spectra were analysed using SCIEX OS software by comparing the response of the endogenous species to internal standard response. All solvents were either HPLC or LC/MS grade and purchased from Sigma-Aldrich (St Louis, MO, USA). Glass Pasteur pipettes and solvent-resistant plasticware pipette tips (Mettler-Toledo, Columbus, OH) were used to minimize leaching of polymers and plasticizers.

### Immunoblotting

For proteins levels analysis, cells were grown in wells of a 6 well plate, transfected and/or treated with CHO/OA (if applicable), washed twice with cold DPBS, scraped and pelleted down in the Eppendorf’s tubes at 1, 000 x g for 5 min at 4°C. Next, cell pellets were resuspended in 100-250 µl of RIPA buffer (50 mM Tris pH 7.4, 150 mM NaCl, 0.1 % SDS, 0.5 % sodium deoxycholate, 1% Triton X-100) with Halt™ Protease & Phosphatase Inhibitor Cocktail. Cell suspensions were incubated on ice for 20 min and pushed through a 23 G needle 12 times, then centrifuged at 21, 000 x g for 10 min at 4°C. Supernatants were collected to the separate tubes, and their concentrations were measured using Pierce™ BCA Protein Assay Kit (Thermo Fisher 23227). Samples were loaded in equal protein amount (10-15 µg of protein) onto house-made 10% SDS-PAGE gel and ran at 110 V for 90 min. Proteins were wet-transferred to 0.45 µm nitrocellulose membrane (Thermo Fisher 88018) at 60 V for 90 min. After transfer, membranes were cut, blocked in 5 % blotting grade blocker (Bio-Rad 1705061) (made in TBST) for 1 h at RT, and placed in primary antibody solution (made in 5 % blotting grade blocker in TBST) for overnight incubation at 4°C. The next day, membranes were washed 3 times for 5 min with TBST buffer, and placed in the secondary antibody solution made in 5 % blotting grade blocker in TBST for 1 h at RT. Membranes were washed 3 times for 5 min with TBST buffer, and then incubated with SuperSignal® West Femto Maximum Sensitivity Substrate (Thermo Fisher 34096) for 2-5 min. Membranes were imaged using Bio-Rad GelDoc imager (HRP settings). Western blot band intensities were measured using Fiji/ImageJ by measuring raw integrated densities of bands with rectangular ROI tool. Band intensities were normalized to the background signal and the loading control signal. Antibodies dilutions: VAT1 Polyclonal Antibody (Invitrogen PA5-95877) 1:1000, Vinculin Recombinant Rabbit Monoclonal Antibody (42H89L44) (Invitrogen 700062) 1:1000, Goat anti-Rabbit IgG (H+L) Secondary Antibody, HRP (Invitrogen, 65-6120).

### Quantitative Real-Time PCR

qPCR analysis was performed using cDNA isolated from RAW 264.7 cells grown onto wells of a 6 well plate, transfected with siCtrl or siVAT1 and treated with LPS (as described earlier). Briefly, cells were collected by washing them twice with cold DPBS, scraping and pelleting them in the Eppendorf tubes. RNA was extracted from cells using Trizol-chloroform method. Briefly, cell pellets were resuspended in 0.5 ml of TRIzol® Reagent (Invitrogen 15596026). Next, 200 µl of chloroform was added to the tubes, followed by vigorous shaking for 15 sec, and 3 min incubation at RT. Cell suspensions were then centrifuged at 12, 000 x g for 15 min at 4°C. Upper aqueous fractions were collected to the separate tubes, and 500 µl of 100 % isopropanol was added to the samples. Tubes were inverted 4 times, incubated at RT for 10 min, and centrifuged at 12, 000 x g for 10 min at 4°C. RNA pellets were then washed with 1 ml of 75 % ethanol (by vortexing), and centrifuged at 7, 500 x g for 10 min at 4°C. Supernatants were removed, and the pellets were air dried, following resuspension in nuclease-free water, and incubation at 55°C for 10 min. cDNA synthesis was performed using 1 µg of RNA, and 4 µl of iScript Reverse Transcription Supermix for RT-qPCR (BIO-RAD 1708841) (total single reaction volume = 20 µl). cDNA synthesis was performed using T100™ thermal Cycler (BIO-RAD), and following program: 1) 25°C for 5 min, 2) 46°C for 20 min, 3) 95°C for 1 min, 4) hold at 4°C. For qPCR reaction 10 µl of SsoAdvanced Universal SYBR® Green Supermix (BIO-RAD 1725274) was used, together with 1 µg of cDNA, 1.6 µl of 20 µM primer mix, and nuclease free water (total single reaction volume = 20 µl). qPCR was performed using BIO-RAD CFX96™ Real-Time System (BIO-RAD C1000 Touch™ Thermal Cycler). mRNA expression levels of target genes were normalized to expression level of commonly used mouse housekeeping gene (Rpl13a) using following primers: 5’-GAGGTCGGGTGGAAGTACCA-3’ (forward), 5’-TGCATCTTGGCCTTTTCCTT-3’ (reverse). Primers used: TNFα (F: 5′-ACTGGCAGAAGAGGCACTCC-3′, R: 5′GCCACAAGCAGGAATGAGAA-3′), IL-1β (F: 5′-TTCAGGCAGGCAGTATCACTC-3′, R: 5′-GAAGGTCCACGGGAAAGACAC-3′), TLR4 (F: 5′-ATGGCATGGCTTACACCACC-3′, R: 5′-GAGGCCAATTTTGTCTCCACA-3′), VAT1 (F: 5′-TCAAGAAGATTTCCCCTAAAGGAGT-3′, R: 5′-TGTCACGCTGAACTGATTCCA-3′).

### Quantification and statistical analysis

Microscopy images were analysed using Fiji/ImageJ, Microsoft Excel, and GraphPad Prism 11. *<u>To quantify LD area per cell area</u>* LipiBlue channel was used. 16-bit images were transformed into max-projection, and individually threshold (due to stain differences between fields of view and treatment conditions). LD area was then divided by cell area, which was normalized to averaged cell area in a given treatment condition. *<u>Quantification of Maltese</u> <u>crosses-positive LDs</u>* was performed using LipiBlue and polarized light channels. 16-bit images were transformed into max-projection, and detectable Maltese crosses were manually counted, and their number was normalized by cell area. To measure protein signal on the LDs, EGFP and LipiBlue channels were used. *<u>Individual LD area</u>* was quantified using TEM micrographs, by manually drawing an area around individual LDs in each treatment conditions.

*<u>Protein signal on the LDs</u>* was quantified on max-projection transformed images, by drawing a line across the LD signal (on EGFP channel), and making plot profile. Plot profile was then used to identify background and protein signal. Background signal was then subtracted from protein signal. If performed in EGFP expressing cells, protein signal was additionally divided by mean EGFP value (normalized by averaged mean EGFP value within treatment condition). In each experiment measured cells were randomly selected. Statistical analyses were performed using GraphPad Prism 11. Each statistical test, together with number of biological (N) and technical (n) replicates is specified in the figure legend.

### Molecular dynamics simulations

#### Structure prediction

A structural model of mouse VAT1 homodimer (UniProt Q62465; 406 residues per subunit) was generated using AlphaFold 3. Model confidence was evaluated using per-residue predicted local distance difference test (pLDDT) scores and the predicted aligned error (PAE) matrix. The model predicted TM-score (pTM) of 0.91, and an interface predicted TM-score (ipTM) of 0.87, indicating high confidence in the overall fold and predicted dimeric arrangement. A 59-residue N-terminal region predicted to be unstructured was removed from each subunit; thus, the 347-residue trimmed VAT1 model was used in all simulations. *<u>Simulations</u>*: All-atom molecular dynamics simulations were performed to examine the association of VAT1 with LD systems with different neutral lipid cores. Each system contained phospholipid monolayers composed of POPC, DOPE, and SAPI at an 88:37:10 ratio, surrounding an approximately 8-nm-thick neutral-lipid core. Three LD core compositions were examined: 1) 100 % TG, denoted as Model 1 ‘TG’; 2) 90 % cholesteryl oleate to 10 % TG, denoted as Model 2 ‘CE’, and 3) triacylglycerol and cholesteryl oleate mixed in a 1:1 ratio, denoted as Model 3 ‘CE 50’ (Figure 4A). The initial LD configurations were obtained from the endpoint structures of previously generated 8-μs LD simulations, in which the lipid distributions had been equilibrated. One VAT1 homodimer was initially positioned in the aqueous phase adjacent to each of the two monolayer interfaces. This arrangement produced equivalent protein loading on both sides of the neutral-lipid core while allowing VAT1 to associate spontaneously with the phospholipid monolayer. All systems were solvated with explicit water containing 0.15 M NaCl. The CHARMM36 force field was used in all simulations. System preparation and equilibration were carried out using GROMACS. Each system was first energy minimized, followed by NVT equilibration with positional restraints applied to the protein and membrane components. The restraints were subsequently released in stages, followed by NPT equilibration with progressively weaker restraints on the protein backbone. Production simulations were performed without positional restraints on Anton3 supercomputers. Simulations were carried out at 310K using a Nosé–Hoover thermostat and at 1 bar using a Martyna–Tobias–Klein barostat with semi-isotropic pressure coupling. A 2.5-fs integration time step was used and van der Waals interactions were shifted and truncated at 12 Å without a long-range dispersion correction. Simulations are extended to obtain approximately 8-10 μs of sampling per replica.

### Ex vivo atherogenesis assay

#### Cells, human plasma, and influenza viruses

Human umbilical vein endothelial cells immortalized by expression of human telomerase reverse transcriptase (HUVEC-hTERT) were generously provided by Dr. Nader Rahimi, PhD (Boston University, Boston, MA, USA). Peripheral blood mononuclear cells (PBMCs) and plasma were obtained from de-identified healthy volunteer blood donors through Carter BloodCare (Dallas, TX, USA). Madin–Darby canine kidney (MDCK) cells used to grow the influenza virus were obtained from the American Type Culture Collection (ATCC) and maintained in Dulbecco’s modified Eagle medium (DMEM) supplemented with 10 % fetal bovine serum (FBS) and 1 % antibiotic (antimycotic solution) at 37 °C in a humidified atmosphere containing 5 % CO₂. Vascular collagen gel cultures were maintained in Human Large Vessel Endothelial Cell Basal Medium, formerly Medium 200 (Gibco-M200500). Influenza A virus A/Puerto Rico/8/1934 (H1N1) (NR-3169) was obtained through BEI Resources, NIAID, NIH. Viral stocks were propagated in MDCK cells and titrated to determine infectious titers, which reached up to 10⁶ plaque-forming units (PFU) ml⁻¹. All procedures involving infectious influenza virus were performed under Biosafety Level 2 (BSL-2) conditions. *<u>Influenza exposure</u>*: HUVEC-hTERT cells and PBMCs were exposed to influenza A A/PR/8/34 (PR8) strain at the indicated multiplicity of infection (MOI; up to 0.1) for 4 h, followed by removal of the virus and additional incubation for up to 48 h. Mock-exposed cultures were handled in parallel. Viral RNA in cells and culture supernatants was quantified by reverse-transcription quantitative polymerase chain reaction (RT–qPCR). We did not interpret viral RNA detection alone as evidence of productive infection, and we independently demonstrated an increase in infectious virus in vascular culture supernatants, with viral titers up to 104 plaque-forming units (PFU) ml⁻¹ in vascular cultures maintained for up to 48 h post-infection. *<u>Ex vivo atherogenesis assay</u>*: We used our previously established ex vivo atherogenesis assay^49–51^. HUVEC-hTERT cells were grown to confluence on type I collagen gels, and PBMCs or RAW 264.7 cells were added in serum-free medium containing 20 % (vol/vol) human or murine plasma or oxidized low-density lipoproteins (LDLox) in concentrations up to 50 ug/ml. After 4 h of transendothelial migration, non-migrated cells were removed. Cultures then continued for up to 48 h to allow the collagen-associated cells to accumulate lipids. In direct-exposure experiments, endothelial cells, PBMCs and RAW 264.7 cells received A/PR/8/34 during the initial 4 h or throughout the 48 h assay. Healthy human PBMCs and plasma came from two independent blood-bank healthy donors and were pooled for the assays. Cells recovered from collagen were assessed by flow cytometry. We excluded debris and doublets; CD11b identified the migrated monocyte-derived population, following the published assay^49–51^. Migration was calculated as the proportion of CD45+CD11b+ cells among the collagen-associated cells recovered. BODIPY staining measured intracellular neutral lipid. We report both the proportion of BODIPY-bright cells among migrated macrophages and their BODIPY median fluorescence intensity (MFI). The distinction between % BODIPY-bright macrophage cells and BODIPY MFI in macrophages matters since the share of cells classified as lipid-laden can saturate while the lipid signal per cell can still change. *<u>Flow cytometry</u>*: We performed immunophenotyping of cells isolated from the collagen gels (collagen gel flow cytometry panel) as previously described^49–51^. After centrifuging cells at 300 x g for 5 min, and washing twice with PBS, stained cells were resuspended in 100 μl of PBS. The cell suspension was blocked at RT for 5 min with 5 μl of Fc blocker (Human TruStain FcX™, Biolegend) to prevent non-specific binding of antibodies. We added appropriate antibodies to each tube and incubated the tubes on ice in the dark for 20 min. Collagen gel cells were stained with fluorochrome-conjugated antibodies for flow cytometric analysis, including Polyclonal VAT1 Antibody (Invitrogen PA5-95877), Brilliant Violet 421™ anti-human CD11b (clone M1/70; BioLegend) to identify monocyte/macrophage populations, Brilliant Violet 785™ anti-human CD45 (clone HI30; BioLegend) as a pan-leukocyte marker, and Alexa Fluor® 647 anti-human CD31 (PECAM-1; clone WM59; BioLegend) to identify endothelial cells. Antibodies were obtained from BioLegend or Thermo Scientific (VAT1). For the experiments with murine RAW 264.7 cells, migrated monocytes were identified with Brilliant Violet 785 anti-mouse CD45 [30-F11] (BioLegend 103149). After 30 min, the cells were washed twice with PBS. For VAT1 staining, an additional staining step was performed with Goat anti-Rabbit IgG (H+L) Secondary Antibody, DyLight™ 650 (BioLegend # 84546). After a 5 min spin, the cells were suspended in 200 μl of ice-cold PBS buffer and transferred to fresh tubes for FACS analysis. Samples were acquired using a Cytek flow cytometer. Instrument settings (cytosettings) for each protocol were tailored with unique voltage and compensation matrices. Data were analysed using FlowJo software. We acquired at least 10000 cells for each analysis and repeated each representative flow plot more than 3 times. Only live, single cells were selected for analysis and gating (i.e., dead cells and aggregates were excluded).

#### RNA Isolation and Quantitative Real-Time PCR in Collagen Gels

After the 48 h *ex vivo* vascular inflammation assay, collagen gels containing endothelial cells and recruited or differentiated immune cells were collected for gene expression analysis. Gels were mechanically disrupted and homogenized, and total RNA was purified using Zymo-Spin IIICG Columns (ZYMO RESEARCH C1006-250-G) according to the manufacturer’s instructions. RNA concentration and purity were assessed by spectrophotometry. Equal amounts of RNA were reverse-transcribed into cDNA using the High-Capacity cDNA Reverse Transcription Kit without RNase inhibitor (Applied Biosystems, Thermo Fisher Scientific 4368813) according to the manufacturer’s protocol. We performed qPCR using SYBR Green chemistry and gene-specific primers. Primers used: human VAT1 (F: 5’-TCAAGAAGATTTCCCCTAAAGGAGT-3’, R: 5’-TGTCACGCTGAACTGATTCCA-3’); human 18S - housekeeping gene, used for VAT1 expression normalisation: (F:5’-GCAGAATCCACGCCAGTACAAG-3’, R: 5’-GCTTGTTGTCCAGACCATTGGC-3’).

