## Supplementary material for "VAT1 enriches on liquid crystalline cholesteryl ester lipid droplets and regulates macrophage lipid storage": Sup Figures and Legends

### Supplementary Figures

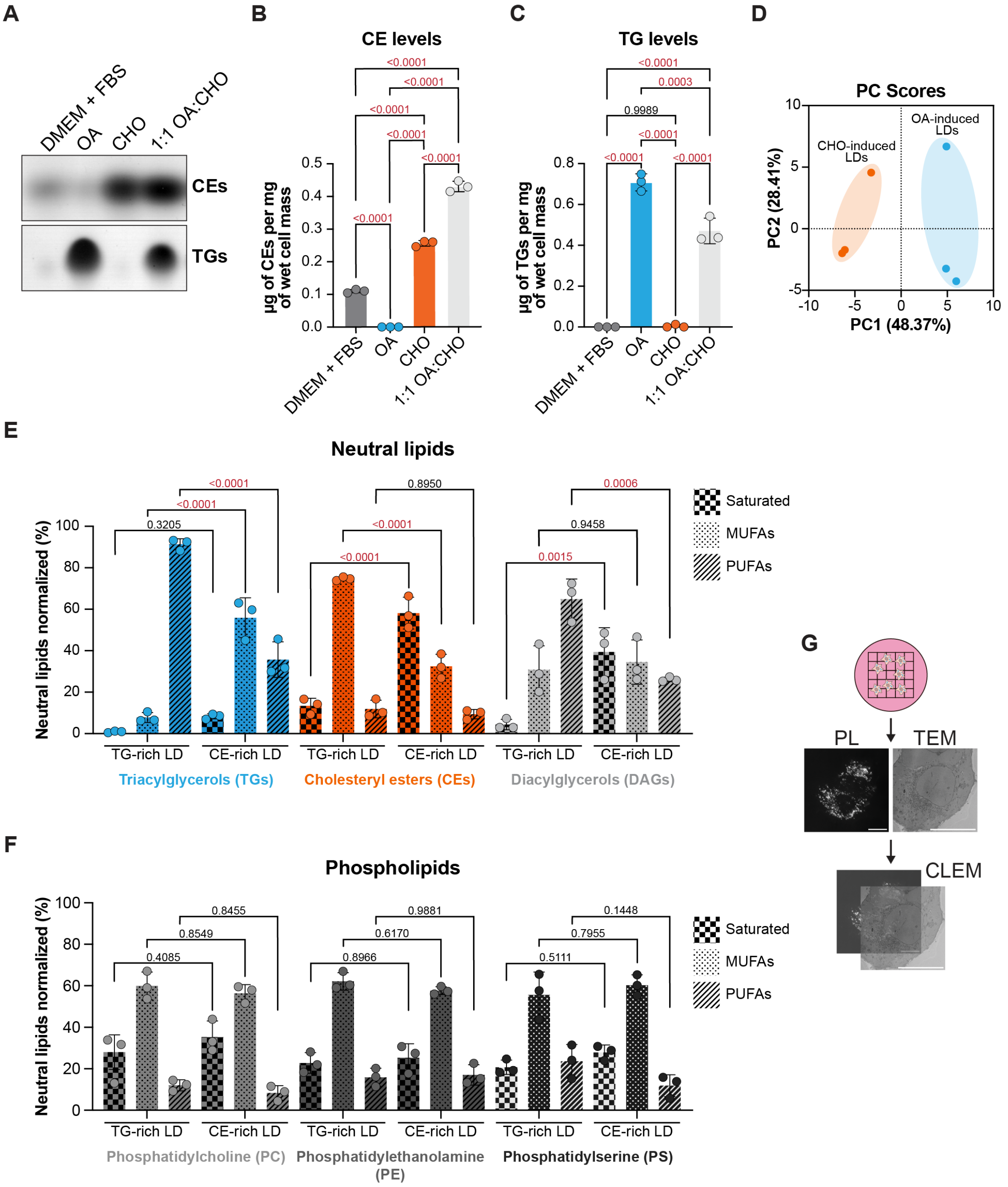

**Supplementary Figure 1, associated with Figure 1: Cell based assay coupled with polarized light and electron microscopy uncover size and compositional differences between TG- and CE-rich LDs.**

**A.** Representative images of thin layer chromatography (TLC) plate showing CE and TG levels in HeLa cells exposed to DMEM + 10 % FBS, 500 µM of OA, 170 µM of CHO and 250 µM of mixed OA:CHO in 1:1 ratio for 18 h prior sample collection.

**B-C.** Quantification of CE (**B**) and TG (**C**) levels presented in Panel A. For each condition, N (biological replicate) = 3. Biological replicate means (colored dots) with SD are displayed. p values were calculated with one-way ANOVA with multiple comparisons.

**D.** PCA plot showing separation of lipidomics samples from CE- or TG-rich LDs, along the major x-axis.

**E.** Lipidomics-based analysis of saturation profiles of neutral lipids (TG - blue, CE - orange, DAG - light grey). For each condition, N = 3. Biological replicate means with SD are displayed. p values were calculated with two-way ANOVA with multiple comparisons.

**F.** Lipidomics-based analysis of saturation profiles of phospholipids (PC - lightest grey, PE - grey, PS - dark grey). For each condition, N = 3. Biological replicate means with SD are displayed. p values were calculated with two-way ANOVA with multiple comparisons.

**G.** Schematic of correlative light electron microscopy (CLEM) setup. In brief, HeLa cells were grown on grided dishes, and imaged with polarized light (PL) microscopy. Next, the same samples were processed for transmission electron microscopy (TEM) imaging.

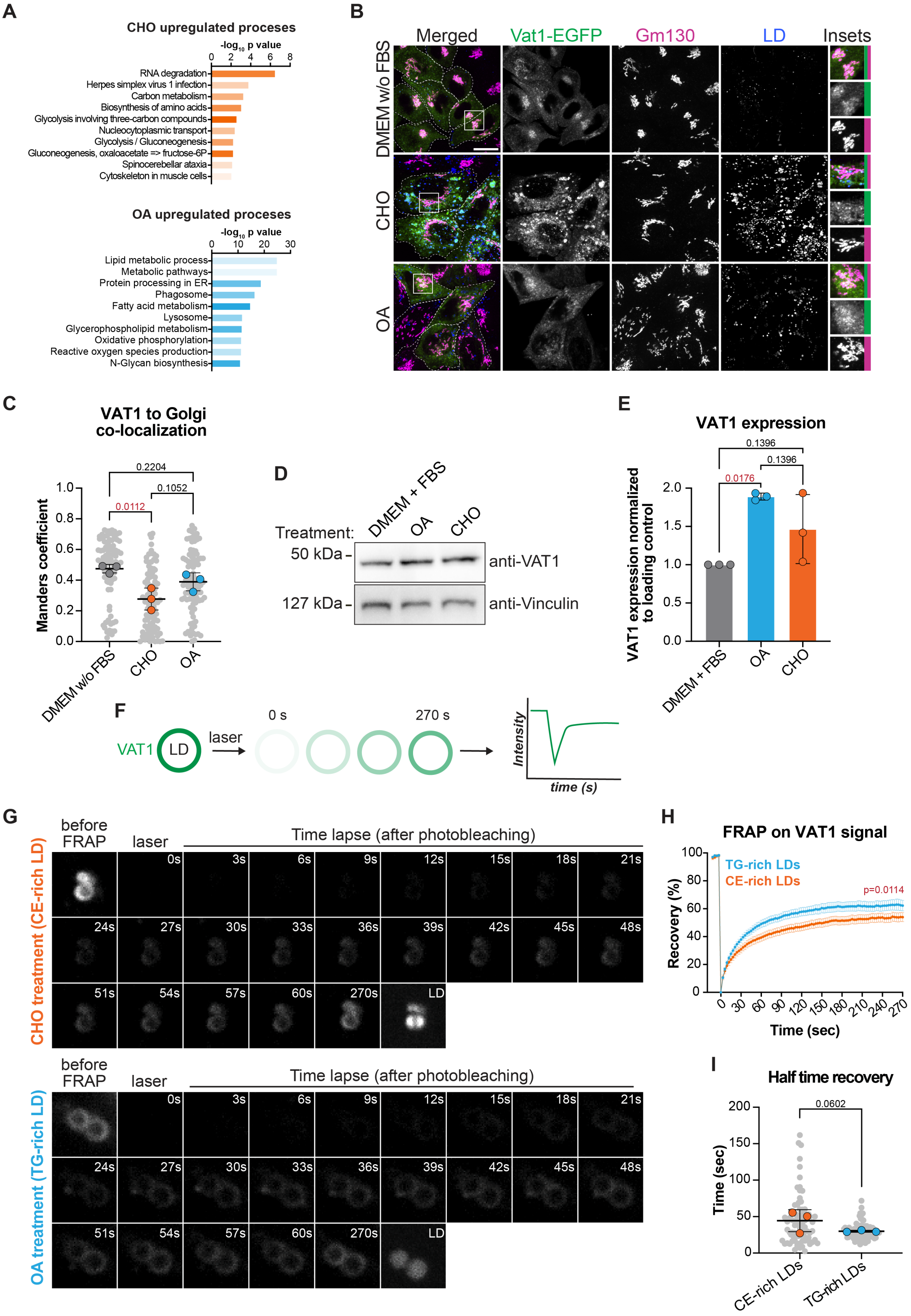

A
CHO upregulated proceses
-log10 p value
0 2 4 6 8
RNA degradation
Herpes simplex virus 1 infection
Carbon metabolism
Biosynthesis of amino acids
Glycolysis involving three-carbon compounds
Nucleocytoplasmic transport
Glycolysis / Gluconeogenesis
Gluconeogenesis, oxaloacetate => fructose-6P
Spinocerebellar ataxia
Cytoskeleton in muscle cells
OA upregulated proceses
-log10 p value
0 10 20 30
Lipid metabolic process
Metabolic pathways
Protein processing in ER
Phagosome
Fatty acid metabolism
Lysosome
Glycerophospholipid metabolism
Oxidative phosphorylation
Reactive oxygen species production
N-Glycan biosynthesis
B
Merged
Vat1-EGFP
Gm130
LD
Insets
DMEM w/o FBS
CHO
OA
C
VAT1 to Golgi co-localization
Manders coefficient
1.0
0.8
0.6
0.4
0.2
0.0
0.2204
0.1052
0.0112
DMEM w/o FBS
CHO
OA
D
Treatment:
DMEM + FBS
OA
CHO
50 kDa
anti-VAT1
127 kDa
anti-Vinculin
E
VAT1 expression
VAT1 expression normalized to loading control
2.0
1.5
1.0
0.5
0.0
0.1396
0.1396
0.0176
DMEM + FBS
OA
CHO
F
VAT1
LD
laser
0 s
270 s
Intensity
time (s)
G
CHO treatment (CE-rich LD)
before FRAP
laser
Time lapse (after photobleaching)
0s 3s 6s 9s 12s 15s 18s 21s
24s 27s 30s 33s 36s 39s 42s 45s 48s
51s 54s 57s 60s 270s LD
OA treatment (TG-rich LD)
before FRAP
laser
Time lapse (after photobleaching)
0s 3s 6s 9s 12s 15s 18s 21s
24s 27s 30s 33s 36s 39s 42s 45s 48s
51s 54s 57s 60s 270s LD
H
FRAP on VAT1 signal
Recovery (%)
100
80
60
40
20
0
TG-rich LDs
CE-rich LDs
p=0.0114
0 30 60 90 120 150 180 210 240 270
Time (sec)
I
Half time recovery
Time (sec)
200
150
100
50
0
0.0602
CE-rich LDs
TG-rich LDs

**Supplementary Figure 2, associated with Figure 2: Proteomics analysis reveals VAT1 as a CE-LD enriched protein.**

**A.** Gene ontology (GO) term analysis of proteins purified from CHO- and OA-induced LDs isolated from RAW 264.7 cells. Graphs show upregulated processes on CE- and TG-rich LDs, with $-\log_{10}$ p value on the x axes, and ten most upregulated processes on y axes (the darker shade, the higher fold change). GO term analysis was performed using online tool PANGEA (PAthway, Network and Gen-set Enrichment Analysis) with protein input being at least 1.5-fold higher compared to the control condition (OA being a control for CHO, and reverse). p values were calculated with hypergeometric testing described in detail in Hu et al.[35].

**B.** Confocal microscopy images of HeLa cells transfected with VAT1-EGFP (green), treated with DMEM w/o FBS (control medium), 500 µM OA and 170 µM CHO for 18 h, following cell fixation and immunostaining with Golgi marker (Gm130, magenta). LDs have been stained with LipiBlue (blue). Dashed lines indicate individual cell borders. Scale bar: 15 µm.

**C.** Quantification of VAT1 to Golgi co-localization (using Manders coefficient) performed on images shown in Panel B. For each condition, N (biological replicate) = 3, n (technical replicate) = 30 cells. Individual data points (small grey dots) and biological replicate means (big colored dots) with SD are displayed. p values were calculated with nested one-way ANOVA with multiple comparisons.

**D.** Representative images of western blot showing endogenous VAT1 expression in RAW 264.7 cells under different cell treatment conditions (18 h incubation with DMEM + 10 % FBS, 500 µM OA and 170 µM CHO).

**E.** Quantification of endogenous VAT1 expression in RAW 264.7 cells shown in Panel D. For each condition, N = 3. Biological replicate means with SD are displayed. p values were calculated with one-way ANOVA with multiple comparisons.

**F.** Schematic of FRAP experiment. In brief, VAT1-EGFP signal was photobleached on CE- or TG-rich LDs through the whole size of LD, and its recovery was monitored for 270 sec.

**G.** Representative confocal images of VAT1-EGFP signal on CE- (top panel) and TG-rich (bottom panel) LDs before and after photobleaching.

**H.** Plot of VAT1-EGFP recovery signal (monitored on CE- and TG-rich LDs) after photobleaching, as shown in Panel G. N = 3, n = 28 ($N_1$), 27 ($N_2$), and 25 ($N_3$) of TG-rich LDs, and 36 ($N_1$), 22 ($N_2$) and 25 ($N_3$) of CE-rich LDs. Biological replicate means with 95 % confidence level are displayed. p value was calculated with nested t test.

**I.** Quantification of half-time recovery of VAT1-EGFP signal (based on data shown in Panel G). N and n are the same for each condition, as described in H. Individual data points and biological replicate means with SD are displayed. p value was calculated with nested t test.

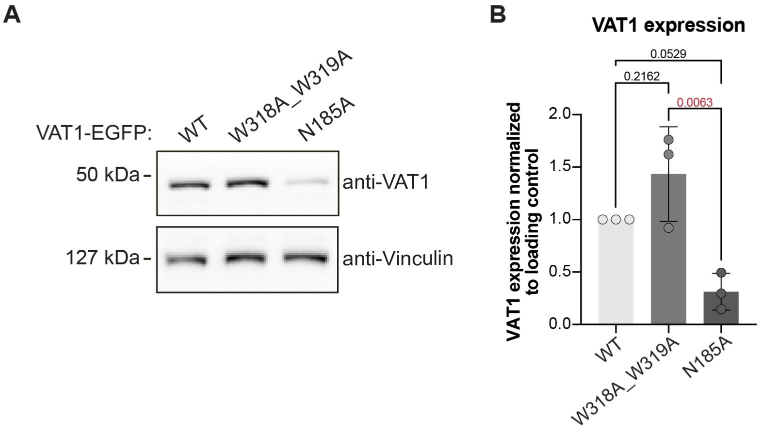


**Supplementary Figure 3, associated with Figure 3: Structure-guided investigation of VAT1’s membrane binding region with two tryptophane residues critical for LD binding.**

**A.** Representative images of western blot showing VAT1-EGFP (WT), and VAT1-EGFP mutants (W319A_W319A and N185A) after 48 h overexpression in HeLa cells.

**B.** Quantification of VAT1-EGFP (WT and mutants) 48 h overexpression in HeLa cells as shown in Panel B. For each condition, N (biological replicate) = 3. Biological replicate means (dots) with SD are displayed. p values were calculated with one-way ANOVA with multiple comparisons.

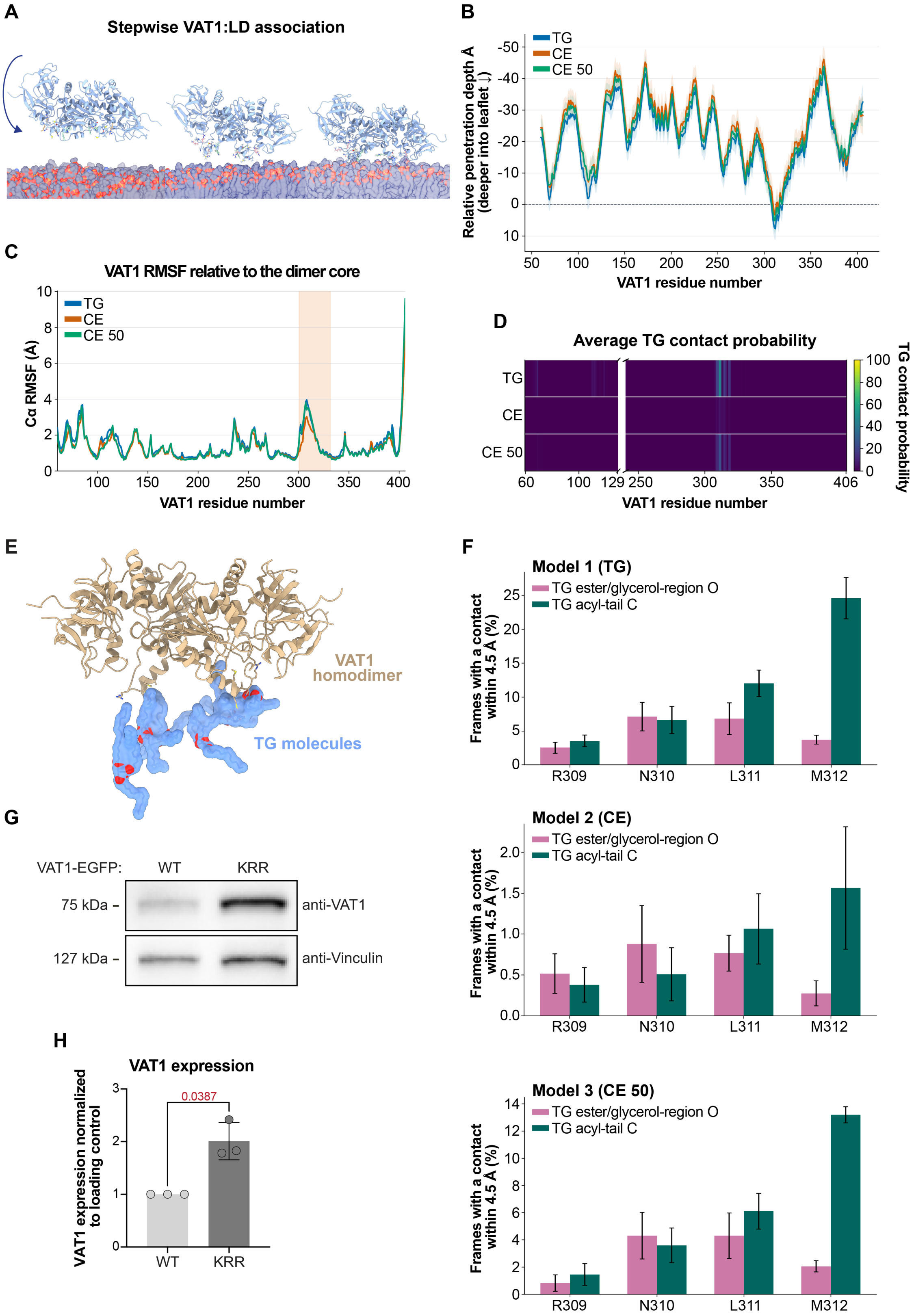

A
Stepwise VAT1:LD association
B
Relative penetration depth Å (deeper into leaflet ↓)
-50
-40
-30
-20
-10
0
10
TG
CE
CE 50
50 100 150 200 250 300 350 400
VAT1 residue number
C
VAT1 RMSF relative to the dimer core
Cα RMSF (Å)
10
8
6
4
2
0
TG
CE
CE 50
100 150 200 250 300 350 400
VAT1 residue number
D
Average TG contact probability
TG
CE
CE 50
60 100 129 250 300 350 406
VAT1 residue number
100
80
60
40
20
0
TG contact probability
E
VAT1 homodimer
TG molecules
F
Model 1 (TG)
TG ester/glycerol-region O
TG acyl-tail C
Frames with a contact within 4.5 Å (%)
25
20
15
10
5
0
R309 N310 L311 M312
Model 2 (CE)
TG ester/glycerol-region O
TG acyl-tail C
Frames with a contact within 4.5 Å (%)
2.0
1.5
1.0
0.5
0.0
R309 N310 L311 M312
Model 3 (CE 50)
TG ester/glycerol-region O
TG acyl-tail C
Frames with a contact within 4.5 Å (%)
14
12
10
8
6
4
2
0
R309 N310 L311 M312
G
VAT1-EGFP: WT KRR
75 kDa – anti-VAT1
127 kDa – anti-Vinculin
H
VAT1 expression
VAT1 expression normalized to loading control
3
2
1
0
0.0387
WT KRR

#### Supplementary Figure 4, associated with Figure 4: Molecular dynamics simulations disclose importance of electrostatic interactions in VAT1 LD docking.

**A.** Representative snapshots from the CE-rich LD simulation illustrating VAT1 association from an initially aqueous state to a membrane-bound state. In each simulation, association was initiated by one membrane-facing wing contacting the monolayer, inducing VAT1 tilting (marked by arrow), and followed by engagement and embedding of the second wing.

**B.** Average membrane-penetration depths relative to the monolayer surface, as defined by the plane of phosphate atoms > 20 Å away from VAT1.

**C.** VAT1 Cα root-mean-square fluctuation (RMSF) profiles averaged across four VAT1 subunits in each LD system. Homodimers were first aligned to their core excluding the double-tryptophan loop (residues 301–331), indicated by shading.

**D.** TG contact probability averaged across 4 VAT1 subunits, highlighting increased neutral lipid contact in the TG and CE 50 LDs relative to the CE LD.

**E.** Representative MD snapshot highlighting VAT1 residues in contact with TG.

**F.** Contact probability with TG glycerol oxygens and acyl-chain carbons for residues with the highest overall TG contact probability in panel D. For each atom group, occupancy was calculated as the percentage of trajectory frames in which the residue’s representative atom was within 4.5 Å of any atom in that group. Values are averaged across VAT1 subunits.

**G**. Representative images of western blot showing VAT1-EGFP (WT), and VAT1-EGFP KRR mutant’s 48 h overexpression in HeLa cells.

**H.** Quantification of VAT1-EGFP (WT and KRR mutant) 48 h overexpression in HeLa cells as presented in Panel G. For each condition, N (biological replicate) = 3. Biological replicate means (dots) with SD are displayed. p values were calculated with one-way ANOVA with multiple comparisons.

#### Supplementary Movie and Table Legends:

**Supplementary Table S1**: Lipid abundances for phospholipids and neutral lipids for OA and Cho stimulated cells, obtained from LC-MS lipidomics.

**Supplementary Table S2:** Proteomics raw data for OA and CHO stimulated LDs from RAW cells.

**Supplementary Movie S1:** Molecular dynamics timelapse of conformational dynamics of VAT1 dimer as it associates with the Model 1 TG LD (100% TG neutral lipids). The white VAT1 structure represents the starting conformation.

**Supplementary Movie S2:** Molecular dynamics timelapse of conformational dynamics of VAT1 dimer as it associates with the Model 2 CE LD (90:10 CE:TG neutral lipids). The white VAT1 structure represents the starting conformation.

**Supplementary Movie S3:** Molecular dynamics timelapse of conformational dynamics of VAT1 dimer as it associates with the Model 3 CE 50 LD (50:50 CE:TG neutral lipids). The white VAT1 structure represents the starting conformation.
